# Azoreductase-mediated electron transfer drives pyocyanin resistance and enhances facilitated fermentation

**DOI:** 10.64898/2026.12.08.772105

**Authors:** Anthony M. Martini, Kalinga Pavan T. Silva, Anupama Khare

**Author notes:** Address correspondence to Anupama Khare. The authors declare no conflict of interest.

## Abstract

Pathogenic bacteria frequently exist in polymicrobial environments where adaptations to other species may alter virulence and community fitness. Here we investigate adaptive mechanisms of *Staphylococcus aureus* to pyocyanin (PYO), an antimicrobial redox-active toxin produced by *Pseudomonas aeruginosa*, which is often co-isolated with *S. aureus* from chronic wound and lung infections. Through experimental evolution, we identified that increased expression of *azoR*, encoding a putative azoreductase from a widely prevalent enzyme family with largely uncharacterized physiological function, confers resistance to both PYO and *P. aeruginosa* spent medium. We show that *azoR* overexpression enhances electron transport chain activity and redox balance in the presence of PYO. Further, AzoR mediates electron transfer *in vitro* from NADH to PYO and to menadione, a soluble form of the native respiratory menaquinone, revealing a previously underappreciated NADH dehydrogenase activity of azoreductases. Surprisingly, subinhibitory PYO concentrations promote *S. aureus* growth under fermentative conditions, with PYO acting as an alternative, interspecies electron shuttle to facilitate fermentation in respiration-deficient mutants, a process further enhanced by *azoR* overexpression. Our work thus reveals NADH dehydrogenase activity as a putative physiological function for AzoR which mediates PYO resistance during both respiration and facilitated fermentation, furthering our understanding of polymicrobial interactions, as well as pathogen metabolism and adaptation.

## INTRODUCTION

Microbial communities comprised of multiple species are ubiquitous in environmental and host-associated ecosystems^1,2^. Interspecies communication within these communities can drive diverse community phenotypes including metabolism, stability, and stress resistance^3–6^. Further, interactions between species can mediate behavioral responses in bacteria, including protective aggregation^7^, motility^8–10^, and metabolic cross-feeding^11–13^ and also drive evolutionary adaptations to interspecies selective pressures^4,14^.

*Staphylococcus aureus* is a highly adaptable and prolific human commensal and opportunistic pathogen^15–18^. Genetic adaptations of *S. aureus* to the host and antibiotics are heavily described in the literature^19–21^, but adaptations to interspecies antimicrobials are less well studied. Interest in this phenomenon is rising in part due to increased appreciation of polymicrobial infections^22^ and interspecies interactions during colonization^23,24^. Particularly during chronic infections, multiple pathogens are frequently observed to co-colonize the infection niche alongside commensals^25–28^. Of considerable research interest is the potential role of interspecies interactions in shaping pathogen fitness, antimicrobial susceptibility, and clinical outcomes for patients with these polymicrobial infections.

*S. aureus* and *Pseudomonas aeruginosa* share several infection niches and are frequent co-colonizers of chronic lung infections, such as in people with cystic fibrosis (CF), and wound infections^29,30^. Approximately 25% of adults with CF are co-colonized by *S. aureus* and *P. aeruginosa*^31^ and chronic co-colonization is the dominant long-term outcome for patients who acquire both pathogens^32^. Among the many virulence factors produced by *P. aeruginosa*, pyocyanin (PYO) – a redox-active toxin and member of the phenazine class of secondary metabolites – is classically associated with chronic *P. aeruginosa* infections due, in part, to high clinical PYO concentrations that are readily apparent via its striking blue pigmentation^33–36^. Based on its prevalence in polymicrobial chronic infections and the coincidence of *S. aureus* and *P. aeruginosa* coinfection, we hypothesized that *S. aureus* could adapt to the presence of PYO.

Given its redox-active nature, *P. aeruginosa-*produced PYO shows antimicrobial activity against other bacterial species via the generation of reactive oxygen species (ROS) as well as disruption of the electron transport chain (ETC) during respiration^37–39^. Disruption of the ETC likely occurs through inhibition of electron transfer from NADH to respiratory quinones via the NADH dehydrogenases^40^. Previously, we showed that loss-of-function mutations in the *S. aureus* global regulator, CodY, conferred tolerance to PYO, allowing for increased survival (but not growth) upon exposure to high concentrations of PYO^41^. Elevated responses to ROS and reduced metabolism in the CodY mutant were responsible for its enhanced survival, indicating that in our experiments, ROS production was a major mechanism for the *S. aureus* killing activity of PYO. Adaptations to PYO and other *P. aeruginosa* antimicrobials in *S. aureus* also include small-colony variant (SCV) formation^42–44^, likely loss-of-function mutations in a quinone-detoxification response regulator^43^, and mutations in amino acid and other membrane transporters^44,45^. In addition, evolutionary sequence alterations in the CydB subunit of cytochrome *bd* oxidase between environmental *Staphylococcus* spp. and *S. aureus* as well as *S. epidermidis* have been observed to determine PYO susceptibility^46^.

Here, we investigate adaptive mechanisms by which *S. aureus* can develop PYO resistance, thereby facilitating growth in higher concentrations of PYO. Using experimental evolution, we identify a single-nucleotide mutation in the putative promoter region of *azoR*, encoding a predicted azoreductase, in PYO resistant isolates. This mutation leads to *azoR* overexpression which confers resistance to both PYO and supernatant from *P. aeruginosa* that contains PYO as well as other *P. aeruginosa* secreted products. We demonstrate that when overexpressed, AzoR mediates PYO resistance during both respiration and fermentation. Extracts from cells overproducing AzoR enhance electron transfer from NADH to menadione in an *in vitro* NADH conversion assay. In the presence of PYO, cells overproducing AzoR show enhanced ETC activity and reduced NADH/NAD^+^ ratio compared to WT, consistent with a role for AzoR in the electron transport chain. Interestingly, PYO alone enhances the growth of *S. aureus* respiration-deficient SCVs, suggesting that *S. aureus* can use PYO to facilitate fermentation. AzoR overexpression further promotes this growth and enhances transfer of electrons from NADH to PYO *in vitro*. Taken together, our data suggests that AzoR can function as an NADH dehydrogenase within the ETC during respiratory inhibition and as a reductase for other electron shuttles such as PYO during facilitated fermentation, promoting growth in the presence of PYO under both conditions.

## RESULTS

### Overexpression of *azoR*, encoding an uncharacterized azoreductase, confers resistance to PYO

We first determined the growth inhibitory effect of PYO on *S. aureus* strain JE2 by quantifying growth kinetics and viable cell counts of back-diluted stationary phase cells cultured with a range of PYO concentrations. This range of ∼5 to 150 µM is consistent with PYO production observed *in vitro* and *in vivo* by *P. aeruginosa*^47–49^, although higher concentrations have also been observed and likely exist in local microenvironments^35,36^. PYO had a concentration-dependent effect on *S. aureus* growth (**Fig 1A**) that impacted its terminal colony forming units (CFU) after 20 hours of cultivation (**Fig 1B**) as well as its total growth (**Fig 1C**) and specific growth rate (**Fig 1D**), both calculated after 12 hours.

**Fig 1.**
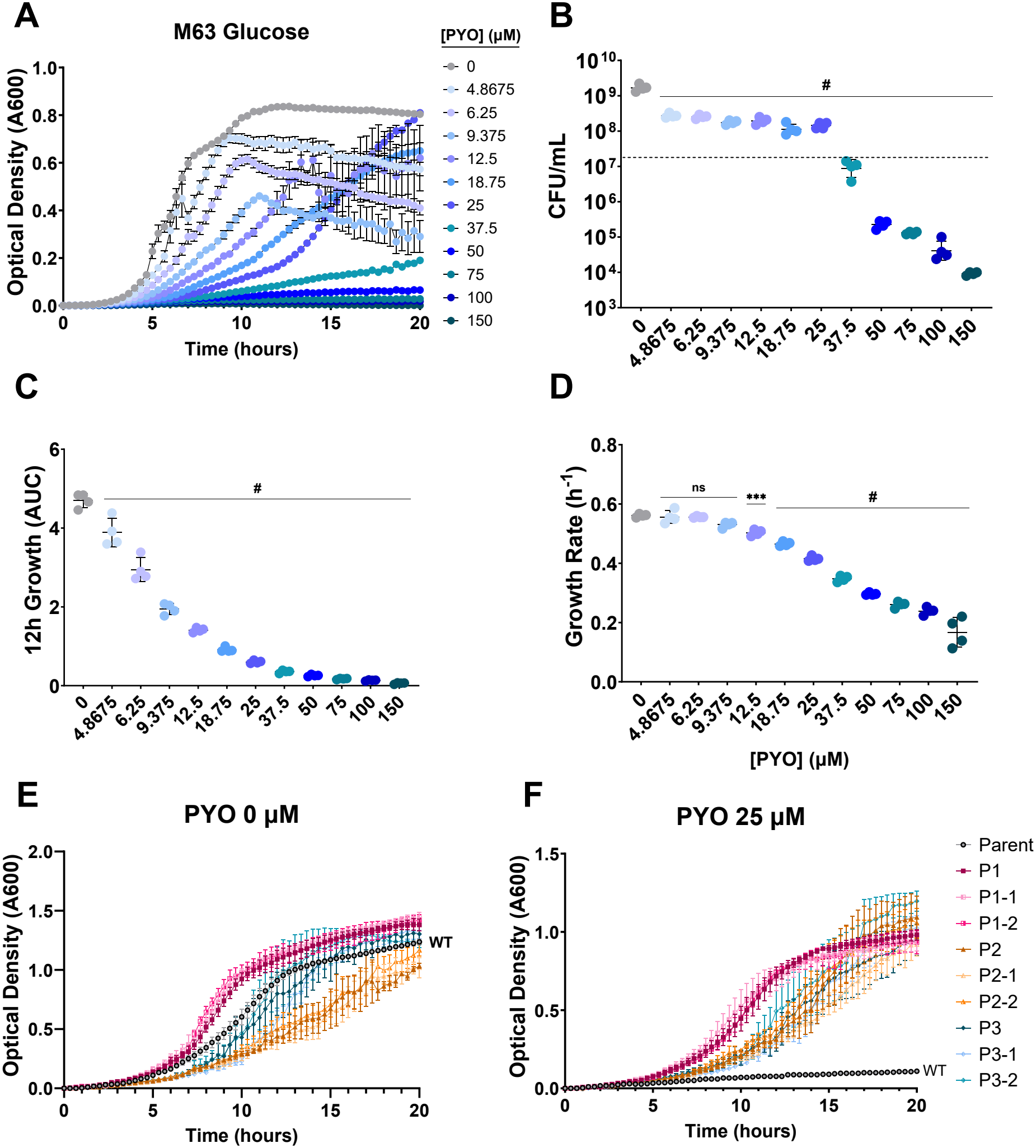
Experimental evolution selects for enhanced growth of *S. aureus* in PYO. (**A**) Growth (measured as OD_600_) over time of back-diluted stationary phase *S. aureus* in the indicated concentrations of PYO. Data shown are the mean ± standard error of four biological replicates. (**B**) Colony forming units (CFU) after 20 hours of growth in the indicated concentration of PYO. Data shown are the geometric mean ± geometric standard deviation of four biological replicates and the dashed line indicates the initial CFU/mL. (**C**) Total growth after 12 hours of growth (measured as the area under the curve (AUC)) in the indicated concentration of PYO. (**D**) Growth rate per hour (*k*) of *S. aureus* over 12 hours of growth in the indicated concentration of PYO. Growth rates were determined using a nonlinear fit of log-transformed OD_600_ measurements. (**C, D**) Data shown are the mean ± standard deviation calculated from the replicates shown in (**A**). (**E-F**) Growth (measured as OD_600_) over time of three independently evolved terminal populations (P1, P2, P3) and two isolates derived from each population (P*n*-1, P*n*-2) grown in (**E**) 0 µM PYO or (**F**) 25 µM PYO. Data shown are the mean ± standard error of three biological replicates. (**B-D**) Significance is indicated for comparison to the DMSO control (0 µM PYO) as determined by a one-way ANOVA using Dunnett’s correction for multiple comparisons (*** ***P*** < 0.001, # ***P*** < 0.0001).

To identify potential genetic adaptations that confer resistance to PYO, we performed experimental evolution by passaging three independent populations of WT *S. aureus* in increasing concentrations of PYO starting from 10 µM, or an equivalent volume of DMSO as a control. Evolutions continued until a final PYO concentration of 90 µM. We observed that populations evolved in PYO and individual isolates from these populations exhibited altered growth kinetics in control (no PYO) conditions (**Fig 1E**) and increased growth in the presence of PYO (**Fig 1F**), indicating that they had acquired resistance to the growth inhibitory effects of PYO.

To identify common mutations associated with PYO resistance among our evolved populations and isolates, we sequenced the genomes of two isolates from each of the three independently evolved populations (**Table 1 and Supp. Table 1**). We additionally sequenced parallel control populations passaged in the absence of PYO to eliminate non-PYO associated adaptation. We observed mutations associated with two genes in all three of our PYO evolved populations, but none of the control populations: *mntA*, that encodes a subunit of a manganese ABC transporter (MntABC), and *azoR*, encoding a putative azoreductase.

**Table 1:** Genes with associated mutations in at least two independently evolved populations.

|  | **Known / Predicted Function** | **Population 1** | **Population 2** | **Population 3** |
|---|---|---|---|---|
| ***azoR*** | Azoreductase / NADH:quinone oxidoreductase | Intergenic (-37) T→C | Intergenic (-37) T→C | Intergenic (-37) T→C |
| ***mntA*** | Manganese transport system subunit | L17I<br>(**C**TT→**A**TT) | L60L<br>(TT**A**→TT**G**) | L60L<br>(TT**A**→TT**G**) |
| ***cspA*** | Cold-shock protein | A60V<br>(G**C**T→G**T**T) |  | G16D<br>(G**G**C→G**A**C) |
| ***ndhC*** | NADH dehydrogenase |  | Δ147 bp (893-1039 nt) | (A)<sub>6→7</sub> (1140 nt) |
| ***SAUSA300_RS11745*** | Uncharacterized membrane protein | G101D<br>(G**G**T→G**A**T) | Q366\*<br>(**C**AA→**T**AA) |  |

We first investigated whether MntA played a role in PYO resistance in the evolved isolates. Two distinct mutations were observed in the coding sequence of *mntA*: a leucine to an isoleucine change (MntA^L17I^) in one population, and a synonymous codon change from TTA to TTG (MntA^L60L^) in two populations (**Table 1**). However, when we replaced the native *mntA* gene in the WT background with either of these evolved alleles via allelic exchange, we observed no significant effect of either allele on PYO resistance at any of the concentrations tested (**SFig 1**). Since PYO can generate reactive oxygen species such as superoxide^36,37,50^ and manganese frequently functions as a cofactor in enzymes that detoxify this ROS^51,52^, we also tested whether these mutant alleles would confer resistance to paraquat-generated superoxide. We observed no effect of either allele on resistance to superoxide (**SFig 2**). Together, these results suggest that the evolved *mntA* mutations do not contribute substantially to high levels of PYO resistance.

We next investigated the role of *azoR* in PYO resistance. In each of the three independently evolved populations, the mutation associated with *azoR* is located 37 bp upstream of the coding sequence and results in a single-nucleotide change (from T to C; hereafter referred to as *azoR\**) in the putative σ^A^ binding site (**SFig 3**). To test the requirement of the *azoR* gene for PYO resistance in the evolved isolate P1-2, we transduced an *azoR*::Tn mutation into P1-2. This transduction disrupts *azoR* function while reverting the associated *azoR\** mutation due to carriage of the WT allele during transduction. The *azoR*::Tn transduction reduced the growth of the P1-2 strain in high concentrations of PYO (**SFig 4**), but had no effect in the WT background, suggesting that a functional *azoR* gene is necessary for PYO resistance in the P1-2 isolate. To test the specific contribution of the evolved *azoR* noncoding mutation to PYO resistance, we replaced the native *azoR* allele with an *azoR\** mutant allele in the WT parent strain. We observed that this mutation alone was sufficient to confer resistance to PYO similar to the P1-2 evolved isolate (**Fig 2A**). Importantly, deletion of the *azoR* open reading frame while retaining the upstream *azoR\** mutation abolished PYO resistance, suggesting that the *azoR\** mutation confers PYO resistance via *azoR*. Further, combining the *azoR\** mutation with the *mntA^L17I^* mutation, both of which are seen in P1-2, did not further increase resistance to PYO, compared to the *azoR\** mutation by itself (**SFig 1**), validating the significance of the *azoR\** mutation in conferring PYO resistance.

**Fig 2.**
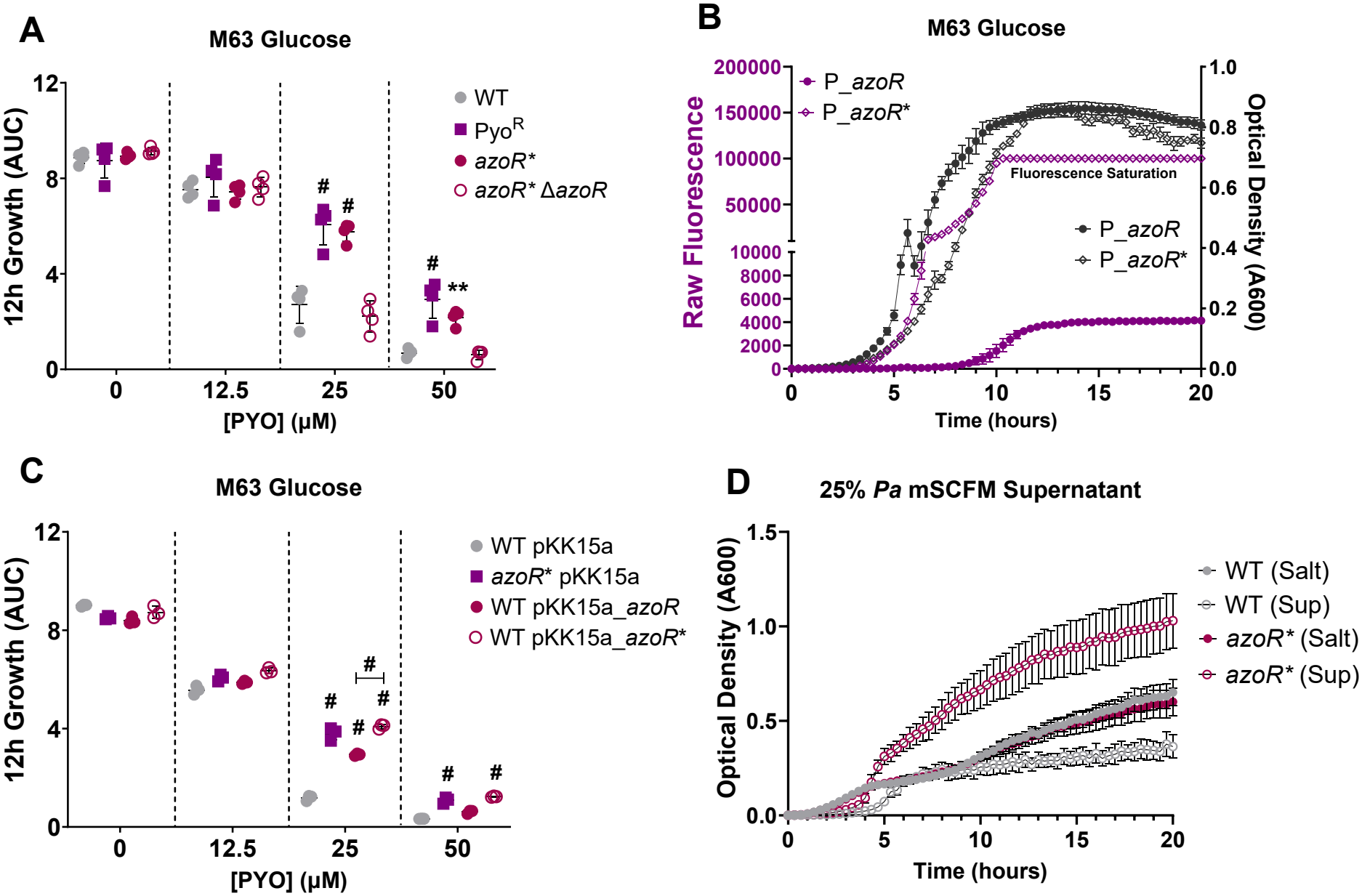
Overexpression of *azoR* confers resistance to PYO and *P. aeruginosa* supernatant. (**A**) Total growth (measured as the area under the curve (AUC)) of the WT, P1-2 evolved isolate, *azoR\**, and *azoR\** Δ*azoR*. Data shown are the mean ± standard deviation of four biological replicates. (**B**) Raw fluorescence (purple) and growth (measured as OD_600_; black) of an *azoR* or *azoR\** dsRed fluorescent promoter reporter. Data shown are the mean ± standard deviation of four biological replicates. “Fluorescence Saturation” indicates the maximum fluorescence measurement value of the plate reader. (**C**) Total growth (AUC) of the WT or *azoR\** mutant carrying an empty pKK15a vector or WT containing pKK15a expressing *azoR* under the WT *azoR* or *azoR\** promoters. Data shown are the mean ± standard deviation of three biological replicates. (**D**) Growth (measured as OD_600_) over time of the WT or *azoR\** grown in 25% salts as a control (filled symbols) or 25% *P. aeruginosa* mSCFM supernatant (open symbols). Data shown are the mean ± standard error of four biological replicates. (**A, C**) Significance is indicated for comparisons to the respective WT empty vector (gray symbol) within each concentration of PYO as determined by a one-way ANOVA using Dunnett’s correction for multiple comparisons (** ***P*** < 0.01, # ***P*** < 0.0001).

Given the noncoding nature of the *azoR\** mutation, we next sought to characterize its effect on *azoR* transcription. The *azoR* transcript levels, as determined by qRT-PCR, were 12.16 (95% CI: 6.013-16.32)-fold higher in the P1-2 evolved isolate compared to the WT parental strain. Further, in a dsRed fluorescent promoter reporter, while the native *azoR* promoter was induced around the transition from exponential to stationary phase, the presence of the *azoR\** mutation resulted in a much earlier and stronger dsRed fluorescence (**Fig 2B**), indicating that *azoR\** leads to increased promoter activity and expression of *azoR*. In addition, we tested several transcription factor mutants (*sarA*::Tn, *srrB*::Tn, and *rsbU*::Tn) for alterations in *azoR* promoter activity, in the presence and absence of PYO. A mutation in *rsbU*, encoding the alternative sigma factor, σ^B^, increased the promoter activity of *azoR* only in the absence of PYO while the other mutations did not have an effect, indicating that σ^B^ may repress *azoR* (**SFig 5**). Additionally, PYO did not significantly alter *azoR* promoter activity in the WT but abolished the increased activity seen in the *rsbU*::Tn mutant.

Next, we tested whether overexpression of *azoR* was sufficient to confer PYO resistance by expressing *azoR* on a low copy plasmid, pKK15a^53^. Compared to the empty vector control, both pKK15a_*azoR* and pKK15a_*azoR\** conferred resistance to PYO (**Fig 2C, SFig 6**). Finally, we asked whether the *azoR\** mutant would confer resistance to *P. aeruginosa* cell-free supernatant which contains all the secreted factors produced by *P. aeruginosa* during growth, including PYO as well as other molecules with antimicrobial properties^54^. We grew *P. aeruginosa* in modified synthetic CF sputum medium (SCFM) that better mimics the nutritional environment observed in CF lungs^55,56^, allowing us to test *S. aureus* growth in naturally produced PYO in the context of a more complex, physiological condition. In the presence of 25% *P. aeruginosa* supernatant, WT growth was inhibited compared to the salts control (**Fig 2D**). In contrast, the *azoR\** mutant exhibited enhanced growth in the presence of 25% *P. aeruginosa* supernatant compared to both the WT and the salts control, indicating that *azoR* overexpression confers resistance to PYO-containing *P. aeruginosa* supernatant.

Taken together, these data show that *azoR* overexpression due to the upstream *azoR\** mutation mediates PYO resistance including in complex *P. aeruginosa* supernatant derived from CF-like nutritional conditions.

### AzoR mediates PYO resistance during respiration-dependent growth independently of ROS detoxification

Azoreductases are classically defined by their ability to cleave azo dyes *in vitro* and facilitate xenometabolism^57,58^, but can also reduce quinones, and detoxifying water-soluble quinones has been proposed to be a major biological function of azoreductases^59,60^. In addition, a shared enzymatic mechanism suggests that azoreductases can function as NAD(P)H quinone oxidoreductases, but significant sequence divergence indicates convergent evolution^61,62^. Azoreductases are also associated with a variety of stress responses, including to heavy metals, temperature, ROS, and thiols^59,60,63,64^, although the physiological mechanisms underlying azoreductase-mediated protection against these stressors remain largely uncharacterized.

To investigate how overexpression of *azoR* mediates PYO resistance, we first tested whether the evolved P1-2 isolate and *azoR\** mutant exhibited resistance to ROS known to be generated by PYO^36,37,50^. We have previously shown that enhanced detoxification of hydrogen peroxide in *S. aureus* promotes survival in the presence of PYO^41^. In addition, other microorganisms adapt to PYO by elevating superoxide-associated stress response systems^39,65^. We observed no difference in growth in the presence of hydrogen peroxide between P1-2 and the WT parental strain (**SFig 7A**). In contrast, P1-2 exhibited resistance to paraquat-derived superoxide (**SFig 7B**), indicating that superoxide may have been a selective pressure in our growth and evolution conditions. However, neither disruption of *azoR* in the P1-2 background (**SFig 7B**) nor the presence of the *azoR\** mutation in the WT background (**SFig 2**) showed altered sensitivity to paraquat, indicating that *azoR* is not responsible for the observed superoxide resistance. Additionally, a double mutant containing both the *azoR\** and *mntA^L17I^* mutations also did not lead to increased paraquat resistance (**SFig 2**). These data suggest that *azoR\** does not mediate PYO resistance via ROS detoxification.

We next tested whether *azoR* overexpression could be detoxifying PYO by growing the *azoR\** mutant in mixed-culture with the WT in the presence of PYO to determine if *azoR\**-mediated PYO resistance would confer cross-protection to the WT. We observed no difference in WT CFU whether grown alone or in combination with the *azoR\** mutant in both the presence and absence of PYO (**SFig 8**), indicating that *azoR\**-mediated PYO resistance does not confer protection to co-cultured cells, and thus resistance to PYO is likely not mediated via detoxification. Due to its redox-active nature, PYO inhibits bacterial respiration, including in *S. aureus*, by disrupting electron flow through the electron transport chain^38,43,66^. In *S. aureus* and most other bacterial respiration systems, electrons are first transferred from NADH to respiratory quinones by the NADH dehydrogenases and then onward to cytochromes and a terminal electron acceptor such as oxygen^67^. PYO likely disrupts electron flow by accepting electrons from NADH via the NADH dehydrogenases^40^. Given that azoreductases are thought to have convergently evolved with and have NAD(P)H quinone oxidoreductase activity^61,62^, we hypothesized that the *azoR\** mutation may allow for continued electron transfer from NAD(P)H to menaquinone, the sole respiratory *S. aureus* quinone, thereby conferring resistance against PYO-mediated electron transport disruption.

We therefore next investigated whether *azoR\** was alleviating this PYO-mediated inhibition of respiration, by testing it under respiration-dependent growth conditions. The PYO evolutions were performed in M63 medium containing glucose, which supports both respiration and fermentation in *S. aureus*. In contrast, in *S. aureus*, glycerol import is followed by ATP-dependent phosphorylation to glycerol-3-phosphate before it feeds into glycolysis, thereby enhancing the requirement for respiration-dependent energy generation, and therefore a functional electron transport chain (ETC)^68–70^. Thus, *S. aureus* grown with glycerol as the main carbon source is likely to be respiration-dependent. Consistent with this expectation, *S. aureus menD*::Tn and *hemB*::Tn mutants, deficient for menaquinone and cytochromes, respectively, which cannot grow in medium containing an unfermentable carbon source, are unable to grow in glycerol (**SFig 9**). Prior work indicates that *S. aureus* can evade respiratory inhibition through fermentation^43,71^, and we predicted that our parental WT strain would thus exhibit greater sensitivity to PYO when grown in glycerol compared to glucose. Indeed, we observed greater *S. aureus* growth inhibition in glycerol versus glucose at multiple concentrations of PYO, especially apparent at 18.75 µM PYO (**Fig 3A**), suggesting that the mechanism of growth inhibition by PYO may include inhibition of respiration. Critically, the *azoR\** mutant exhibited *azoR*-dependent PYO resistance in glycerol (**Fig 3B**), indicating that it confers resistance to PYO in respiration-dependent conditions. Overexpressing either of the native NAD(P)H dehydrogenases, *ndhC* or *ndhF* in similar conditions did not result in PYO resistance, indicating that this is specific to *azoR* (**SFig 10**).

**Fig 3.**
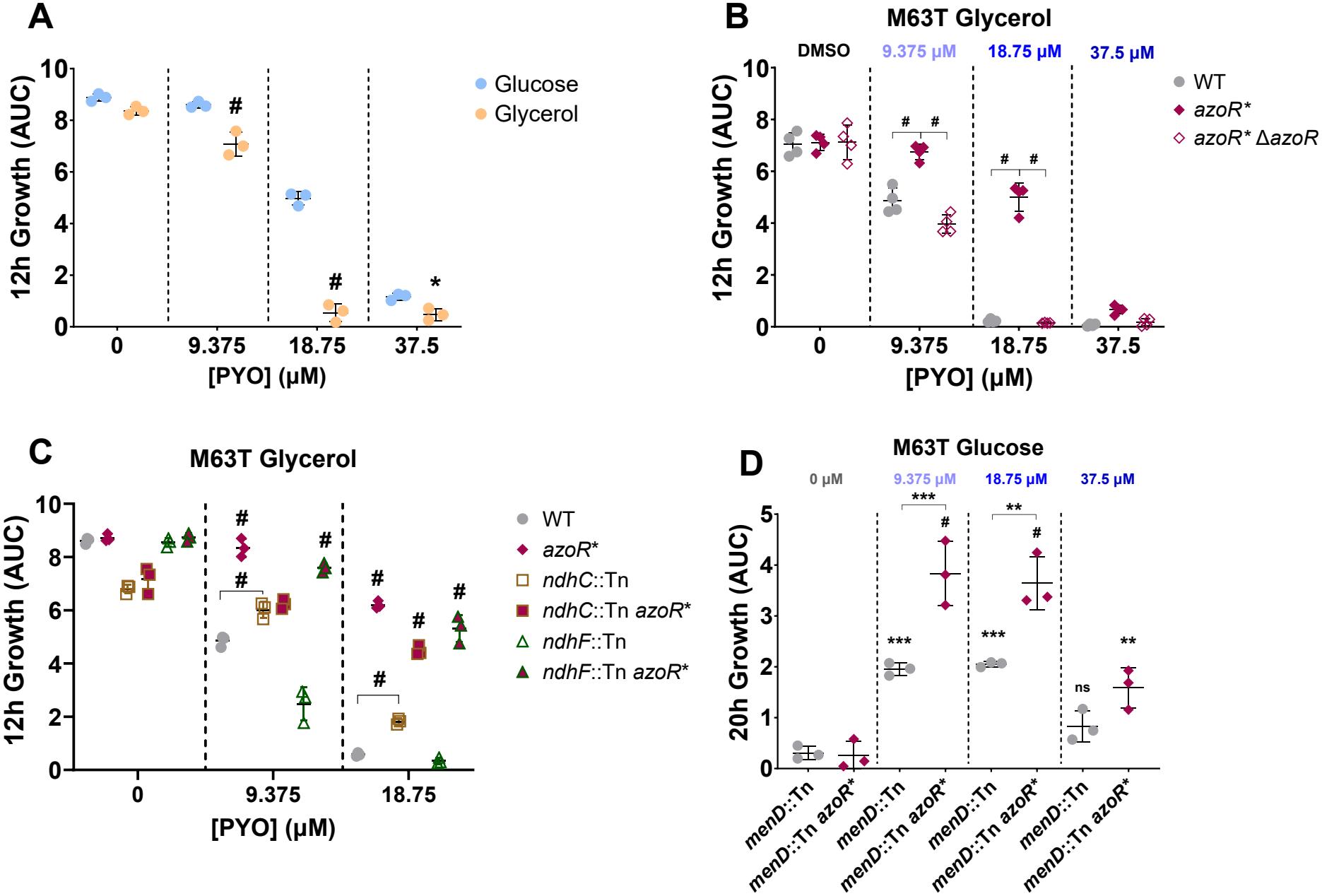
*azoR\** confers PYO resistance in both respiration- and fermentation-dependent conditions. (**A-D**) Total growth (measured as area under the curve (AUC)) of (**A**) parental *S. aureus* grown with glucose or glycerol used as the carbon source, (**B**) WT, *azoR\**, and *azoR\** Δ*azoR* grown with glycerol used as the carbon source, (**C**) WT, the *azoR\** mutant, and canonical NADH dehydrogenase mutants with or without an *azoR\** mutation with glycerol used as the carbon source, and (**D**) a respiration-deficient *menD*::Tn mutant with glucose used as the carbon source. (**A-D**) Data shown is the mean ± standard deviation of three biological replicates. Significance is shown for the indicated comparisons or for comparisons to (**A**) growth in glucose within each PYO concentration, (**B-C**) the respective parent strain within each PYO concentration, or (**D**) the 0 µM PYO condition, as determined by a one-way ANOVA using (**A-C**) Dunnett’s correction for multiple comparisons, or (**D**) Tukey’s correction for multiple comparisons (* ***P*** < 0.05, ** ***P*** < 0.01, *** ***P*** < 0.001, # ***P*** < 0.0001).

We also tested whether components of the ETC or tricarboxylic acid (TCA) cycle were essential for *azoR\**-mediated PYO resistance by transducing transposon mutants in ETC components into the *azoR\** background. The *azoR\**-mediated PYO resistance was retained in knockout mutants of the individual TCA cycle enzymes (**SFig 11**), individual cytochromes (**SFig 12A, B**), as well as the canonical NADH dehydrogenases (NDHs) individually (**SFig 12C, D**), and in combination (**SFig 13**). Interestingly, disruption of *ndhC*, encoding the native NADH dehydrogenase, resulted in increased growth at intermediate PYO concentrations in comparison to the WT or disruption of *ndhF*, encoding the native NADPH dehydrogenase^72^ (**Fig 3C** and **SFig 14**). Consistent with this observation, we observed mutations expected to result in NdhC loss-of-function in two of our independently evolved populations (**Table 1**), suggesting that disruption of *ndhC* is advantageous during growth in PYO.

*P. aeruginosa* produces another respiratory toxin, HQNO, that disrupts electron transfer within cytochromes^46,73^. Given their similarities in disrupting electron transfer and respiration, we tested whether *azoR\** could also provide resistance to HQNO. We observed no difference in growth between WT and the *azoR\** mutant in either glucose- or glycerol-containing medium in HQNO (**SFig 7C**), indicating that the resistance afforded by *azoR* overexpression is specific to PYO.

Previous work identified a likely inactivating missense mutation in *qsrR*, a quinone stress response regulator, that conferred strong resistance to PYO when combined with a mutation in *menD* in *S. aureus* strain Newman^43^. The resistant strain showed increased expression of *azo1*, a distinct azoreductase that uses NADPH as an electron donor to reduce azo dyes^74^. Although the growth conditions and strain background used in that work are different from ours, we tested whether a *qsrR* deletion in WT would confer PYO resistance. Interestingly, we observed no effect of the *qsrR* deletion on PYO resistance in conditions with glucose as the primary carbon source but did observe partial resistance when glycerol was used (**SFig 15**). We also tested whether direct overexpression of *azo1* would induce resistance to PYO. In contrast to *azoR*, expression of *azo1* on a multicopy plasmid was not sufficient to confer PYO resistance (**SFig 10**). Together, these results indicate that PYO inhibits *S. aureus* growth by disrupting respiration and *azoR\** mediates PYO resistance during respiration, likely via mechanisms distinct from those described previously.

### Overexpression of *azoR* also facilitates *S. aureus* growth in PYO under fermentative conditions

NDHs have recently been shown to function as the primary reductase for PYO and other phenazines in *P. aeruginosa*^40^, contributing to its survival in hypoxic conditions by promoting redox balance via transfer of electrons from NADH to PYO and consequent regeneration of NAD^+^^75,76^. This mode of metabolism, termed facilitated fermentation^77^, generates energy via substrate-level phosphorylation and achieves redox balance via reduction of an extracellular, non-canonical electron shuttle, such as PYO, which can diffuse into and out of the cell and be reoxidized by reacting with molecular oxygen or ferric iron^66,78^. Thus, NDHs may contribute to metabolism beyond their canonical role of endogenous electron transfer within the ETC and function in fermentative, rather than respiratory, conditions.

Given the proposed role of azoreductases as NAD(P)H quinone oxidoreductases, similar to canonical NDHs, we tested whether *azoR\** would also confer PYO resistance in fermentative conditions. We generated the respiration-deficient *menD*::Tn and *hemB*::Tn mutants in the *azoR\** background, neither of which grew when glycerol was provided as the sole carbon source (**SFig 9**). Using glucose, which supports fermentation, as the primary carbon source, we observed that *azoR\** conferred PYO resistance in the *menD*::Tn and *hemB*::Tn mutants (**Fig 3D** and **SFig 16**). Surprisingly, even just the addition of PYO substantially increased the growth of the *menD*::Tn and *hemB*::Tn mutants in contrast to its typical growth-inhibitory activity, and this was further enhanced by *azoR\** (**Fig 3D** and **SFig 16**). Consistent with the requirement for fermentation, we did not observe significant growth enhancement in *menD*::Tn or *hemB*::Tn due to either PYO or the *azoR\** allele when using glycerol as the primary carbon source (**SFig 9**). These data suggest that in the absence of respiration, PYO can function as an electron shuttle for facilitated fermentation even in *S. aureus*, and overexpression of *azoR* promotes this facilitated fermentation, further supporting the function of AzoR as an NDH.

### a*zoR* overexpression promotes ETC activity and NADH/NAD^+^ balance in PYO

To directly investigate whether AzoR can function as an NDH, we tested whether *azoR\** cell extracts would promote the conversion of NADH to NAD^+^ *in vitro*, using purified menadione as the electron acceptor to reflect the physiological electron acceptor of *S. aureus*, menaquinone. When combined with menadione and NADH, extracts from *azoR\** cells converted NADH significantly faster compared to WT cells (**Fig 4A, B**). Deletion of the *azoR* ORF in the *azoR\** background reverted this accelerated conversion of NADH.

**Fig 4.**
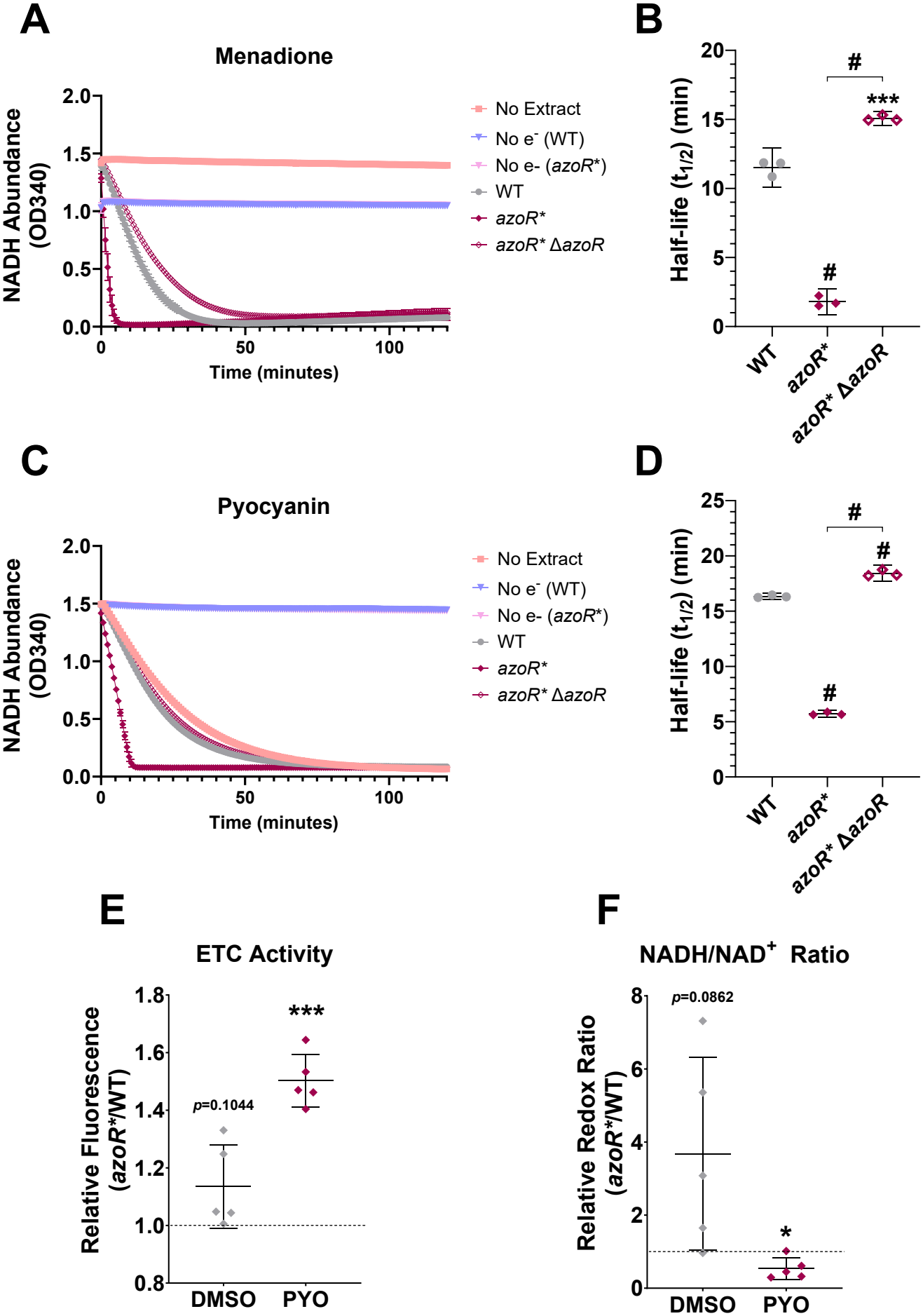
*azoR\** facilitates electron transfer from NADH *in vitro* and increases ETC activity and redox balance in PYO. (**A, C**) Conversion of NADH to NAD^+^ measured by loss of absorbance at 340 nm over time using WT, *azoR\**, and *azoR\** Δ*azoR* mutant cell extracts, using the electron acceptor (**A**) menadione or (**C**) PYO. (**B, D**) Half-life (t_1/2_) of the reaction (time to 50% conversion) as determined by interpolating a standard curve (sigmoidal, 4PL) onto data from **A** and **C**, respectively. (**E**) Relative reductase activity of the *azoR\** mutant grown in the DMSO control or 37.5 µM PYO compared to the WT activity in the same condition. (**F**) Relative ratio of NADH to NAD^+^ of the *azoR\** mutant grown in the DMSO control or 37.5 µM PYO compared to the WT ratio in the same condition. (**E, F**) The dashed line indicates the relative value of WT. Data shown are the (**A-D**) mean ± standard deviation of three biological replicates, and (**E, F**) mean ± standard deviation of five biological replicates. Significance is shown for comparisons to (**B, D**) the WT or for the indicated comparisons as determined by a one-way ANOVA using Tukey’s correction for multiple comparisons, and (**E, F**) the respective WT as determined by a two-tailed Welch’s t test (* ***P*** < 0.05, *** ***P*** < 0.001, # ***P*** < 0.0001).

A Δ*azoR* mutant alone converted a lower percentage of total NADH (**SFig 17**). In addition, disruption of both canonical NDHs resulted in a reduced amount and rate of NADH conversion compared to WT, which was further exacerbated by disruption of *azoR* (**SFig 17**). We also tested, using *S. aureus* strain Newman, whether *azoR* overexpression would restore NADH conversion ability in single and double mutants of the native NDHs. In each mutant, we observed that overexpression of *azoR* enhanced NADH conversion (**SFig 18**). These data suggest that AzoR can function as an NDH, transferring electrons from NADH to menadione even in the absence of the native NDHs, and loss of native AzoR production can impair NADH conversion.

Given that overexpression of *azoR* mediates enhanced growth in PYO during facilitated fermentation, we predicted that AzoR can directly transfer electrons from NADH to PYO. To test this, we replaced menadione with PYO as the electron acceptor in our *in vitro* NADH conversion assay. Despite higher background, likely due to PYO facilitating the direct conversion of NADH, we observed a significant increase in NADH conversion with *azoR\** extracts compared to WT (**Fig 4C, D**), consistent with a functional role for AzoR in transferring electrons from NADH to PYO, and therefore in facilitated fermentation.

Next, we tested whether the *azoR\** mutant would exhibit greater ETC activity compared to WT when grown in PYO. Cells were stained with RedoxSensor™ Green, an indicator of ETC reductase activity, prior to substantial growth disparities between the *azoR\** and WT strains. We observed a significant increase in fluorescence in *azoR\** cells compared to WT in PYO (**Fig 4E**), suggesting that *azoR* overexpression facilitates ETC activity in PYO. We also extracted and quantified NADH and NAD^+^ from the same samples to determine if enhanced ETC activity would correspond to differences in intracellular NADH/NAD^+^ ratios. In conditions where respiration is limited, the ratio of NADH to NAD^+^ typically increases due to inefficient conversion^79^. In *azoR\** cells, we observed a significant decrease in the ratio of NADH to NAD^+^ in PYO compared to WT, consistent with enhanced respiration and ETC activity (**Fig 4F**).

## DISCUSSION

In this study, we define overexpression of the azoreductase AzoR as a novel genetic adaptation of *S. aureus* that confers resistance to the interspecies antimicrobial PYO. We provide evidence for a physiological role of azoreductases in ETC function by transferring electrons from NADH to native respiratory quinones (**Fig 5, Top**), thereby circumventing the inhibition of electron transfer between native NDHs and menaquinone by PYO. Further, we show that PYO, though usually antagonistic in its effects on *S. aureus*, can instead confer a growth benefit under fermentative conditions, which can be enhanced by *azoR* overexpression. We thus propose that AzoR participates in facilitated fermentation mediated by PYO along with native NDHs (**Fig 5, Bottom**). Together, these results describe a previously unappreciated mechanism of how *S. aureus* is able to resist the antimicrobial effects of PYO through changes in electron metabolism, contributing to our understanding of interspecies microbial interactions, metabolic redundancy, and the functions of azoreductases in bacterial physiology.

**Fig 5.**
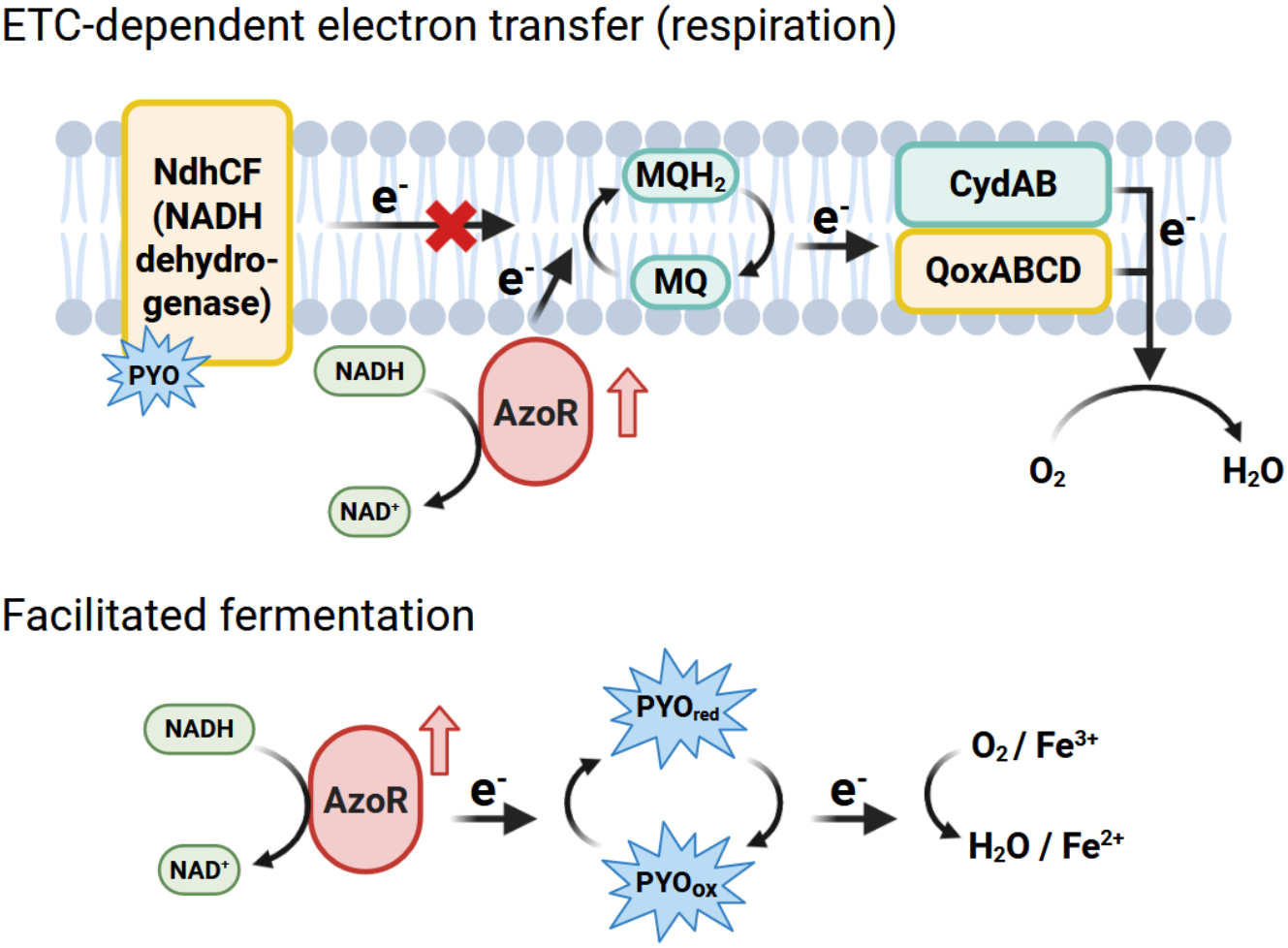
Proposed model of AzoR function within the ETC and in facilitated fermentation. (Top) During respiratory-inhibition by PYO, overexpression of *azoR* facilitates electron flow through the ETC by transferring electrons from NADH to menaquinone. The activity of the native NDHs, NdhC and NdhF, are curtailed in the presence of PYO. (Bottom) In the presence of PYO and a fermentable carbon source, increased *azoR* expression augments the rate of electron transfer between NADH and PYO, thereby regenerating NAD^+^. Increased NAD^+^ availability permits more efficient fermentation and enhanced growth.

Azoreductases are a diverse family of enzymes that are widely prevalent in microorganisms^58^. They are predicted to be NADH quinone oxidoreductases and experimental evidence of this activity has largely been focused on their ability to detoxify exogenous water-soluble, and often toxic, quinones^58–60,62,64^. In contrast, our work describes an as-yet unappreciated function of azoreductases within the ETC and respiration, transferring electrons from NADH to the native respiratory quinones. The proposed enzymatic activity of AzoR is consistent with that of canonical NDHs despite significant sequence divergence^61^. In contrast to AzoR and other azoreductases, NDHs are integral membrane proteins which are localized in proximity to membrane-sequestered respiratory quinones^80^. In *S. aureus*, PYO is expected to inhibit respiration by interactions with native NDHs as has been shown in *P. aeruginosa*^40^. Although AzoR is not predicted to be an integral membrane protein, *azoR*\*-mediated AzoR overproduction confers PYO resistance during respiration-dependent growth (**Fig 3B**), including in the absence of native NDHs (**Fig 3C**, **SFig 12, 13**), and promotes electron transfer from NADH to menadione *in vitro* (**Fig 4A, B, SFig 17, 18**). Thus, AzoR likely functions as an NADH dehydrogenase in these conditions. Deletion of *azoR* in a double *ndhC ndhF* mutant further reduces NADH conversion *in vitro* (**SFig 17**), supporting this proposed physiological enzymatic function of AzoR, and highlighting the metabolic redundancy that may exist even in ETC function. This is also consistent with the observation that a double *ndhCF* mutant retains respiratory functions in *S. aureus*^81^, possibly mediated, in part, due to AzoR function. That *azoR\** does not mediate resistance to HQNO (**SFig 7C**), another respiratory toxin produced by *P. aeruginosa* that inhibits electron transport within cytochromes^46,73^, is also consistent with a specific function of AzoR as an NADH dehydrogenase in the ETC analogous to the canonical NDHs.

Interestingly, we observed that disruption of *ndhC*, encoding the native NADH dehydrogenase, provided a modest growth advantage compared to WT in PYO (**Fig 3C, SFig 14**). This suggests that NdhC could be highly susceptible to antagonism by PYO, allowing for futile transfer of electrons from NADH to PYO instead of through the ETC, thereby inhibiting growth. Two of our three evolved populations contained likely loss-of-function mutations in *ndhC* (**Table 1**), consistent with this hypothesis. Selection of *azoR\** mutants in PYO thus likely reflects increased electron transfer through the ETC while NdhC function is inhibited.

Compared to the WT, *azoR\** grown in PYO enhances ETC activity (**Fig 4E**) and rebalances the redox pool in a manner consistent with increased respiration (**Fig 4F**). In contrast, experiments with a mixed WT/*azoR\** population did not reveal any cross-protection (**SFig 8**), indicating that *azoR\**-mediated resistance is likely not based on inactivation of PYO. We also did not observe direct protection against ROS commonly generated by PYO (**SFig 2, SFig 7A, B**). Together, these data further indicate that AzoR plays a productive role in electron transport through the ETC during respiratory inhibition by PYO, thereby conferring resistance.

In addition to their canonical role in the ETC, NDHs are key mediators of extracellular electron transfer (EET) in a variety of microorganisms, including *P. aeruginosa, Listeria monocytogenes,* and *Lactiplantibacillus plantarum*^75,82,83^. In this mode of electron transfer, intracellular electrons are acquired by an electron shuttle, such as PYO, capable of diffusion into the extracellular space, where it can become oxidized and subsequently re-enter the cell to become re-reduced^84^. NDHs have been shown to function as the primary facilitators of electron transfer from NADH to PYO and other phenazines in *P. aeruginosa*^40^, and their activity contributes to *P. aeruginosa* survival in hypoxic conditions via phenazine-mediated EET, which facilitates redox balance^75,76^. Although it had been speculated that interspecies electron shuttles may represent an underappreciated mode of growth in polymicrobial environments^77,85^, examples of this phenomenon between bacterial species had not been previously described. Interestingly, we found that subinhibitory concentrations of PYO alone improved the growth of a menaquinone-deficient, fermentation-dependent small-colony variant (SCV) *S. aureus* mutant in the presence of glucose, but not glycerol (**Fig 3D, SFig 9, 16**), suggesting that *S. aureus* also benefits from the electron shuttling properties of PYO in fermentative conditions^66,76^. This growth was further enhanced by *azoR\**, and consistent with this observation, *azoR\** cell extract enhanced NADH conversion to NAD^+^ *in vitro* when PYO was used as the electron acceptor (**Fig 4C, D**). Further, the *azoR\** mutant not only exhibited increased growth in *P. aeruginosa* supernatant compared to the WT but also grew better than the salts control (**Fig 3D**). This could be due to residual nutrients in the supernatant compared to the nutrient-deficient salts control or because of EET mediated by PYO. Together, these observations suggest that *S. aureus* can benefit from EET functions of PYO in fermentative conditions, and this may have broader effects on *S. aureus* physiology in different environmental conditions, such as during biofilm formation, as it does in *P. aerugunosa*^85,86^. *S. aureus* SCVs are also frequently isolated from chronic infections^87–90^, including where they coexist with *P. aeruginosa* and may benefit from the presence of PYO rather than being antagonized. The ability of diverse host and environmental niches to support fermentation suggests that facilitated fermentation mediated by interspecies electron shuttles could contribute to colonization and infection dynamics in polymicrobial environments^77,85^.

Azoreductases are broadly distributed phylogenetically and associated with diverse stress responses^59,60,63^. However, the native biological functions of azoreductases are not well understood^61,62^. In the absence of PYO, we identified *rsbU*, encoding the alternative transcription factor, σ^B^, as a repressor of *azoR* (**SFig 5**), suggesting that it may be natively induced under σ^B^-responsive stress conditions^91,92^. Interestingly, in the *rsbU*::Tn background, addition of low concentrations of PYO repressed *azoR* promoter activity. PYO also did not activate the *azoR* promoter in the WT, indicating that PYO-mediated stress in our experimental conditions does not induce *azoR* expression. The *azoR* gene (occasionally misannotated as *acpD*, an acyl carrier protein phosphodiesterase, in both *S. aureus* and *E. coli*^93,94^) is regulated in response to oxacillin treatment and the *vraST* two-component system^95^, as well as manuka honey^96^, and is strongly induced by blue light treatment^97^. Another study revealed a 2- to 4-fold enhanced expression of *azoR* in two of eight periprosthetic joint infection patients compared to the *in vitro* control^98^. Whether *azoR* plays a functional role in the response to these stresses and during infection, however, is not known. A functional role for azoreductases in virulence and intraspecies competition is seen in *P. aeruginosa* where deletion of *azoR1* resulted in attenuated virulence in an acute murine lung infection model and reduced fitness in mixed *in vitro* cultures^99^. Our data indicates that AzoR facilitates respiration and redox metabolism during respiratory inhibition, but additional functions for AzoR and Azo1 in *S. aureus* physiology, virulence, and intra- and interspecies interactions remain to be investigated.

Together, our results show that interspecies stresses can elicit adaptations in unappreciated or functionally redundant metabolic pathways that may nonetheless be tuned to counter these stresses. We speculate that some of these uncharacterized pathways are likely to be important in native niches including polymicrobial contexts that are not reflected in typical laboratory conditions. These observations also illustrate a broader duality of molecular interspecies interactions: that a single antimicrobial may exhibit either antagonistic or beneficial effects on growth depending on the environment. This variability highlights the complexity of even pairwise interspecies interactions and the broad landscape of dynamic interactions possible within polymicrobial communities.

## MATERIALS AND METHODS

### Bacterial strains and growth conditions

*S. aureus* strain JE2, a plasmid-cured derivative of the USA300 wound-infection strain LAC^100,101^, was used for these investigations. Strains and plasmids used in this study are described in **Supp. Table 2**. Bacteria were cultured in modified M63 medium (13.6 g/L, KH_2_PO_4_, 2 g/L, (NH_4_)_2_SO_4_, 0.4 µM ferric citrate, 1 mM MgSO_4_; pH adjusted to 7.0 with KOH) supplemented with 0.3% glucose, 1x ACGU solution (Teknova), 1x Supplement EZ (Teknova), 0.1 ng/L biotin, and 2 ng/L nicotinamide. For some assays, M63 was supplemented with 2 mg/mL of tryptone and a total ferric citrate concentration of 2.0 µM, referred to as M63T. Unless otherwise noted, cultures were grown at 37°C with shaking at 300 rpm. Solid growth medium was made using Luria-Bertani Agar (LBA) (Difco) or Bacto Tryptic Soy Broth (Difco) and 15 g/L of Bacto Agar (Difco).

Synthetic CF sputum medium^55,56^ (SCFM) was modified (referred to as mSCFM) to improve the growth of *S. aureus*, increase buffering capacity, and provide a physiological balance of iron sources. mSCFM is formulated as follows: 1X MOPS Buffer (Teknova [M2101]), 0.5X ACGU (Teknova [M2103]), 7.5X Gibco MEM Essential Amino Acids (ThermoFisher [11130051]), 15X Gibco MEM Non-Essential Amino Acids (ThermoFisher [11140050]), 81 mM NaCl, 15 mM KCl, 1.3 mM NaH_2_PO_4_, 1.25 mM Na_2_HPO_4_, 0.35 mM KNO_3_, 3 mM dextrose, 9.3 mM L-lactic acid, 0.7 mM ornithine, 1.76 mM CaCl_2_, 1.5 mM MgCl_2_, 2 µg/mL nicotinic acid, 2 µg/mL thiamine HCl, 200 µM ρ-aminobenzoic acid, 100 µM pyridoxal hydrochloride, 70 µM xanthine, 75 µM hypoxanthine, 10 µM pantothenic acid, 0.5% Vitamin K1-Hemin (BD [212354]), 2 µM ferric citrate, 2 µg/mL ferritin (Sigma [F4503]), 25 µM 2,2’-dipyridyl, and adjusted to pH ∼6.8 with NaOH. Freshly prepared medium was filter sterilized using a 0.22 µm Steriflip (Millipore Sigma [SCGP00525]) and stored at 4°C for up to 2 weeks. The salt base used as a control is comprised of only the MOPS buffer, NaCl, KCl, NaH_2_PO_4_, Na_2_HPO_4_, and KNO_3_ components.

Pyocyanin (from *Pseudomonas aeruginosa*, Sigma-Aldrich [P0046]) (PYO) was resuspended to a concentration of 10 mM in dimethyl sulfoxide (DMSO), stored at -30°C, and used at the concentration(s) indicated for each experiment.

### Construction of mutant strains

Primers used for cloning and verification are listed in **Supp. Table 3**. Transposon insertions in NTML strains were verified by PCR and Sanger sequencing. Transductions were performed using φ85 as previously described^102^. Briefly, overnight cultures containing the transposon of interest were diluted 1:100 in a 125 mL Erlenmeyer flask containing 10 mL of LB and grown for 2 hours (OD_600_ ∼1.0) at 37°C with shaking at 300 rpm. Then, cultures were supplemented with 150 µL of 1M CaCl_2_ followed by the addition of 1-10 µL of empty phage, and incubation was continued overnight. Culture lysates were centrifuged for 10 minutes at ∼4,000 rcf and the supernatant filtered with a 0.45 µm syringe filter. Subsequently, 100 to 1000 µL of phage lysate was used to transduce 1 mL of overnight culture of the recipient strain supplemented with 15 µL of 1M CaCl_2_ in 15 mL conical tubes. Cultures were incubated as above for 20 minutes, at which point 200 µL of 200 µM sodium citrate was added, mixed by inversion, and centrifuged as above. Cells were then resuspended in LB containing ∼2.0 mM sodium citrate, incubated as above for 1 hour, and then centrifuged as above. Transduced cells were concentrated 2-fold and 100-200 µL plated on at least three LBA plates containing 10 µg/mL erythromycin. Cells were grown at 37°C for up to 48 hours.

Cloning for allele-replacement was performed using pIMAY* as previously described^103^. Briefly, the mutant *azoR* and *mntA* alleles were amplified with ∼900+ bp of homology on each side and cloned into pIMAY*. ∼1 ug of purified plasmid isolated from *E. coli* DC10B was transformed into electrocompetent *S. aureus* JE2 and directly selected for integration by incubation at 37°C as previously described^104^. Integration was confirmed following additional overnight culture under antibiotic selection at 37°C using primers specific for plasmid integration. Integrated strains were then cultured at 28°C overnight for multiple passages without selection and plated on LBA containing 20 mM para-chlorophenylalanine (PCPA) and 50 ng/µL anhydrotetracycline grown at 28°C. Chloramphenicol-sensitive colonies were screened by PCR and Sanger sequencing to identify the mutant allele.

### Pyocyanin (PYO) resistance assays

The susceptibility of cells to PYO was determined by monitoring optical density and colony-forming units (CFU). For CFU measurements, overnight cultures were inoculated 1:200 into 14 mL polystyrene test tubes containing 1 mL of fresh, pre-warmed M63 supplemented with the indicated concentration of PYO or DMSO control. Cultures were incubated for 20 hours with shaking and then serially diluted in sterile phosphate-buffered saline (PBS; Quality Biological) before plating on LBA using the 6×6 drop plate method^105^. Plates were incubated overnight at 37°C and then enumerated to determine bacterial CFU/mL. For optical density measurements, overnight cultures were inoculated 1:200 into fresh, pre-warmed M63; 100 uL of bacterial suspension was aliquoted in duplicate into wells of a transparent 96-well flat-bottom (microtiter) plate containing 2 – 10 μL dilutions of PYO yielding the indicated final concentrations. Microtiter plates were incubated at 37°C with orbital shaking at 807 cpm in a kinetic plate reader (BioTek Synergy H1). Optical density was measured every 20 minutes for 20 hours at an absorbance of 600 nm (OD_600_). During data analysis, each well was adjusted for background using an initial OD_600_ measurement, and these data were then analyzed using the default settings for each analysis in GraphPad Prism. Area under the curve (AUC) was calculated independently for each replicate using the OD_600_ measurements from 0 to 12 hours or 0 to 20 hours for the respiration-deficient SCV mutants that are slow-growing (data shown in **Fig. 3D, SFig 9**, and **SFig 16C**). Growth rate (h^-1^) was calculated by performing a nonlinear fit (exponential growth) of log-transformed OD_600_ on each independent replicate from 0 to 12 hours. The total area or growth rate for each replicate was then aggregated for each condition for statistical analysis.

### Laboratory evolution experiments

To select for PYO resistance, overnight cultures were diluted 1:100 into 14 mL polystyrene test tubes containing 1 mL of fresh, pre-warmed M63 supplemented with 10 µM PYO or an equivalent volume of DMSO. Cultures were incubated with shaking for 24 to 48 hours. Following incubation, cultures were diluted 1:100 into fresh M63 supplemented with either the same concentration of PYO or DMSO (if the current culture was the first at that concentration), or 10 μM more PYO than the current concentration (i.e., bacteria were grown twice in a given concentration of PYO and then grown in a higher concentration.) This procedure was repeated up to growth in 90 μM of PYO when cultures were plated, and individual colonies selected for further characterization and whole-genome sequencing (WGS).

### Prediction of *azoR* promoter features

The σ^A^ binding and transcription start sites were identified using the *S. aureus* Expression Data Browser (https://genoscapist.migale.inrae.fr/aeb/; locus tag SAOUHSC_00173)^106^. Putative -10 and -35 sequences within 189 nucleotides upstream from the *azoR* CDS were predicted using BPROM^107^.

### *Pseudomonas aeruginosa* supernatant growth assays

Overnight cultures of *P. aeruginosa* cultured in mSCFM were washed once in PBS and inoculated to an OD_600_ of 0.01 in 12 mL of fresh, pre-warmed mSCFM in a 125 mL flask. Cells were cultured for 20 hours at 37°C with shaking at 300 rpm and then pelleted by centrifugation at 4,000 rcf for 20 minutes. Supernatant was filter sterilized using a 0.22 µm Millex PVDF syringe filter (Millipore Sigma [SLGVR33RS]) and stored at -30°C until use.

For growth assays, *S. aureus* overnight cultures were grown in mSCFM and washed once in PBS. Cells were inoculated to an OD_600_ of 0.025 in mSCFM containing 25% of sterile *P. aeruginosa* mSCFM supernatant or an equivalent volume of the salt base as a control^108^. Cells were cultured and the OD_600_ monitored over time using a microplate reader as described above.

### Fluorescent promoter reporter assay

Primers used to clone the *azoR* and *azoR\** promoter alleles and dsRed.T3 into plasmid pKK15a are described in **Supp. Table 3**. Overnight cultures of WT *S. aureus* or transposon mutants expressing dsRed from the WT *azoR* allele, the *azoR\** allele, or a promoterless control on plasmid pKK15a were washed once with PBS and inoculated to an OD_600_ of ∼0.025 in fresh M63. 100 μL of bacterial suspension was aliquoted in duplicate into wells of a black 96-well flat-bottom plate (Costar [3603]) containing no supplement or 2 – 10 μL PYO or DMSO, as appropriate. Microtiter plates were incubated at 37°C with orbital shaking at 807 cpm in a kinetic plate reader (BioTek Synergy H1). Optical density and fluorescence were measured every 20 minutes for 20 hours at an absorbance of 600 nm (OD_600_) and excitation/emission of 560/587 nm, respectively. During data analysis, each well was adjusted for background using an initial OD_600_ and fluorescence measurement. Fluorescence is reported as either raw fluorescence or OD_600_-normalized fluorescence as indicated. In cases where the fluorescence exceeded the capacity of the plate reader to obtain a true value, fluorescence was set to the detection limit of 100000 and indicated by ‘fluorescence saturation’ within the figure.

### Generation of *S. aureus* cell extracts and quantification of NADH activity

*S. aureus* overnight cells were washed once in PBS and resuspended to an OD_600_ of 0.025 in 1.5 mL of fresh M63T + glycerol. Cells were cultured for 20 hours at 37°C with shaking, transferred to 2 mL conical screw cap microcentrifuge tubes (Fisher Scientific [02-681-375]) and pelleted by centrifugation for 5 minutes at 14,400 rcf. Cell pellets were resuspended in 1 mL of resuspension buffer (10 mM Tris base, 140 mM choline chloride, 10% glycerol) and stored at -30°C. Cell suspensions were thawed on ice and approximately one-half volume of 0.1 mm diameter soda lime glass beads (Biospec Products [11079101]) were added to each tube. Cells were broken using a Bead Mill 4 Mini Homogenizer (Fisher Scientific [15-340-164]) over five 45-second cycles at maximum speed in a 4°C cold room. Cell suspensions were incubated on ice for at least 2 minutes between cycles. Cell debris was pelleted by centrifugation at 16,200 rcf for 10 minutes at 4°C and the supernatant cell extract transferred to a fresh microfuge tube to be stored at -30°C.

NADH activity was quantified using an *in vitro* assay based on published methods^109,110^. Each reaction was prepared in the well of a transparent 96-well plate containing 125 µL of solution consisting of: 51 µL of water, 50 µL of reaction buffer (100 mM HEPES, 40 mM MgSO_4_, 0.2% Triton X-100), 4 µL of electron acceptor (12.5 mM menadione in 100% ethanol or 1 mM PYO in DMSO), and 20 µL of *S. aureus* cell extract normalized to a total protein concentration of 2 mg/mL (A280). The reaction was initiated by the rapid addition of 75 µL of 1.2 mM NAD(P)H or water as a control. NADH concentration was measured spectrophotometrically in a microplate reader heated to 37°C using an absorbance of 340 nm every 45 seconds over 2 hours. Half-life (t_1/2_) was determined individually for each replicate by interpolating a standard curve (sigmoidal, 4PL) onto the OD_340_ measurements. IC50s from each replicate were aggregated for each condition for statistical analysis. Controls without an electron acceptor contained an equivalent volume of 100% ethanol or DMSO as appropriate and controls without cell extract contained an equivalent volume of resuspension buffer.

### Measurement of bacterial electron transport chain (ETC) activity

Overnight cultures of *S. aureus* grown in M63 + glycerol were washed in PBS and resuspended to an OD_600_ of 0.2 in 1.6 mL of fresh, pre-warmed M63 + glycerol containing either 37.5 µM PYO or an equivalent volume of DMSO as a control. Cells were cultured at 37°C with shaking at 300 rpm for 1.5 hours (DMSO control) or 6 hours (PYO). 100 µL of cell culture was transferred to wells of a black-walled 96-well plate (Corning) containing10 µL of 0.1 mM *Bac*Light RedoxSensor Green (Invitrogen [B34954]) to measure ETC reductase activity. Medium containing PYO or DMSO without bacterial cells and the fluorescent dye was used for background subtraction. Cells were then incubated for 10 minutes at room temperature in the dark. Excitation/emission at 450/670 nm were measured in a microplate reader and normalized to the OD_600_.

### Extraction and quantification of NADH and NAD^+^ from *S. aureus*

NADH and NAD^+^ from *S. aureus* were extracted using procedures based on the NADH/NAD-Glo Assay kit (Promega). For each condition, approximately 1.4 mL of culture (transferred from the cell cultures used for the ETC activity assay) was centrifuged for 1 minute at 16,200 rcf and immediately placed on ice. Supernatant was then aspirated and the cells were stored at -80°C. Frozen cell pellets were resuspended in 100 µL of ice-cold PBS and kept on ice. An equal volume of 0.2N NaOH supplemented with 1% cetyltrimethylammonium bromide (CTAB) was added to the cell suspension, mixed thoroughly by pipetting, and half of the suspension transferred to a new tube containing 50 µL of 0.4N HCl. Cell suspensions were incubated at 60°C for 15 minutes and then cooled on ice for 10 minutes. To the cell suspensions containing 0.4N HCl, 50 µL of 0.5 M Trizma base (pH 10.7) was added and vortexed immediately for approximately 5 seconds. To the cells resuspended in only NaOH, 100 µL of Trizma/HCl solution (1:1 Trizma base and 0.4N HCl) was added and vortexed as previously. NADH and NAD^+^ were quantified directly from 50 µL of cell suspension using the default luminescence setting on a BioTek Synergy H1 plate reader.

### Whole-genome sequencing

Genomic DNA from *S. aureus* was isolated using a DNeasy Blood & Tissue Kit (Qiagen) with the addition of 5 μg/mL lysostaphin (Sigma) to the pretreatment regimen described for Gram-positive bacteria. Sequencing libraries were prepared using the Illumina Nextera XT DNA Library Preparation Kit, as per the manufacturer’s instructions, and sequenced by the CCR Genomics Core using a NextSeq 75 Cycles High Output kit for single-end sequencing. Sequence files were pre-processed using fastp^111^ and mutations in the evolved isolates were identified with Breseq^112^ using the JE2 reference genome on NCBI (NZ_CP020619.1) as the reference.

### Quantitative real-time PCR (qRT-PCR)

RNA from *S. aureus* overnight cultures grown in M63 was stabilized using RNAprotect Bacteria Reagent (Qiagen [76506]) according to the manufacturer’s instructions and stored at -80°C. RNA was isolated using a Total RNA Plus Purification Kit (Norgen [48300]) with some modifications for *S. aureus*. Briefly, cryo-preserved bacterial pellets were resuspended in 100 μL of TE buffer containing 3 mg/mL lysozyme and 50 μg/mL lysostaphin and incubated for 30 minutes at 37°C. Volumes of Buffer RL and 95% ethanol used in the protocol were increased to 350 μL and 220 μL, respectively. Following elution of total RNA, any remaining genomic DNA was removed by TURBO DNase (Thermo Fisher [AM2238]) treatment using the two-step incubation method as detailed in the manufacturer’s instructions.

Random primers and SuperScript III Reverse Transcriptase (ThermoFisher Scientific [18080044]) were used to synthesize cDNA. *dnaN* was used as a reference gene based on the observation that its expression is not altered by PYO^41^. cDNA diluted to ∼10 ng/µL was mixed with primers for either *azoR* or *dnaN* (**Supp. Table 3**) and Applied Biosystems Power SYBR Green PCR Master Mix (ThermoScientific [4367659]) in a Microamp EnduraPlate Optical 384-Well Clear Reaction Plate (ThermoFisher Scientific [4483273]). qRT-PCR was run on a QuantStudio 5 Real-Time PCR Machine (ThermoFisher Scientific [A28140]). Expression of *azoR* was normalized to *dnaN* and the fold change determined by comparing *azoR* expression in the P1-2 isolate to the WT parent.

### Statistics

Statistical analysis of data was performed using GraphPad Prism 10.3.1 (GraphPad Software, San Diego, CA, United States). Significance was determined by one-way analysis of variance (ANOVA), two-way ANOVA, and unpaired *t* test as indicated in the figure legends. Log-scale values were log-transformed prior to statistical analysis.

## Accession number(s)

The whole-genome sequencing data have been deposited at NCBI Short Read Archive (SRA) (https://www.ncbi.nlm.nih.gov/geo/) under accession number PRJNA1546110.

## ACKNOWLEDGMENTS

We acknowledge the Center for Cancer Research (CCR) Genomics Core for whole-genome sequencing. This work used the computational resources of the NIH High Performance Computing Biowulf Cluster (http://hpc.nih.gov). We thank Dr. Thomas Kehl-Fie for the *S. aureus* strain Newman and the isogenic Δ*ndhC,* Δ*ndhF,* and Δ*ndhC* Δ*ndhF* mutants, Dr. Susan Gottesman and Dr. Kumaran Ramamurthi for comments on the manuscript, and members of the Khare, Gottesman, Storz, and Ramamurthi labs for helpful discussion and feedback. This work was supported by the Intramural Research Program of the NIH, National Cancer Institute, CCR. The contributions of the NIH authors are considered works of the United States Government. The findings and conclusions presented in this paper are those of the authors and do not necessarily reflect the views of the NIH or the U.S. Department of Health and Human Services.

