## Supplemental Tables and Figures for "Azoreductase-mediated electron transfer drives pyocyanin resistance and enhances facilitated fermentation"

**Supp. Table 1**: **All predicted mutations in evolved populations and isolates**. D1-3 indicate three independent DMSO control evolved populations. P*n*-*i* indicates a PYO evolved isolate *i* from population *n*. Mutations highlighted in bold are further described in the manuscript.

| D1 | D2 | D3 |
| --- | --- | --- |
| -- | -- | *agrC* $(A)_{7→6}$ |
| **P1-1** | **P2-1** | **P3-1** |
| ***azoR* (intergenic (-37) T→C)** | ***azoR* (intergenic (-37) T→C)** | ***azoR* (intergenic (-37) T→C)** |
| ***mntA* (L17I (CTT→ATT))** | ***mntA* (L60L (TTA→TTG))** | ***mntA* (L60L (TTA→TTG))** |
| *cspA* (A60V (G**C**T→G**T**T)) | -- | *cspA* (G16D (G**G**C→G**A**C)) |
| *RS11745* (G101D (G**G**T→G**A**T)) | *RS11745* (Q366* (**C**AA→**T**AA)) | -- |
| -- | ***ndhC* (Δ147 bp (893-1039 nt))** | ***ndhC* ($(A)_{6→7}$ (1140 nt))** |
| *cspA* (A60V; G**C**T→G**T**T) | *sarS* [$(T)_{6→7}$] | *cspA* (G16D; G**G**C→G**A**C) |
| *mutM* (R130C; **C**GT→**T**GT) | intergenic (*RS00715* ← / → deoD) (C→T) | *argR* $(T)_{6→7}$ |
| *nadD* (E94D; GA**G**→GA**T**) | *mgrA* (E103*; **G**AA→**T**AA) | *rpoB*(H506R; C**A**C→C**G**C) |
| *rpoC* (R193I; A**G**A→A**T**A) | Intergenic (*RS04470* → / → *lipA*) (T→A) | *mntC* (A46D; G**C**T→G**A**T) |
| *lytS* (G354V; G**G**A→G**T**A) | *RS04560* (Δ147 bp) | *RS04560* (Δ147 bp) |
| *rnjB* (A336D; G**C**T→G**A**T) | *RS06095* (+A) | *thrS* $(TCA)_{4→3}$ |
| *RS11745* (G160D; G**G**T→G**A**T) | *RS11745* (Q366*; **C**AA→**T**AA) | *ytxJ* $(A)_{7→6}$ |
| *RS09765* (G32D; G**G**C→G**A**C) | -- | intergenic (*lacA* ← / ← *RS11875*) (C→A) |
| *RS10580* (Δ32 bp) | -- | *perR* (R20*; **C**GA→**T**GA) |
| *RS12515* (G87V; G**G**T→G**T**T) | -- | -- |
| *merR* (W143C; C**G**C→C**A**C) | -- | -- |
| *traP* (S145I; A**G**T→A**T**T) | -- | -- |
| **P1-2** | **P2-2** | **P3-2** |
| ***azoR* (intergenic (-37) T→C)** | ***azoR* (intergenic (-37) T→C)** | ***azoR* (intergenic (-37) T→C)** |
| ***mntA* (L17I (CTT→ATT))** | ***mntA* (L60L (TTA→TTG))** | ***mntA* (L60L (TTA→TTG))** |
| *cspA* (A60V (G**C**T→G**T**T)) | -- | *cspA* (G16D (G**G**C→G**A**C)) |
| *RS11745* (G101D (G**G**T→G**A**T)) | *RS11745* (Q366* (**C**AA→**T**AA)) | -- |
| -- | ***ndhC* (Δ147 bp (893-1039 nt))** | ***ndhC* ($(A)_{6→7}$ (1140 nt))** |
| *cspA* (A60V; G**C**T→G**T**T) | *sarS* [$(T)_{6→7}$] | *cspA* (G16D; G**G**C→G**A**C) |
| *mutM* (R130C; **C**GT→**T**GT) | intergenic (*RS00715* ← / → deoD) (C→T) | *argR* $(T)_{6→7}$ |
| *nadD* (E94D; GA**G**→GA**T**) | *mgrA* (E103*; **G**AA→**T**AA) | *rpoB*(H506R; C**A**C→C**G**C) |

| | | |
| --- | --- | --- |
| *rpoC* (R193I; A**G**A→A**T**A) | intergenic (*RS04470* → / → *lipA*) (T→A) | *mntC* (A46D; G**C**T→G**A**T) |
| *lytS* (G354V; G**G**A→G**T**A) | *RS04560* (Δ147 bp) | *RS04560* (Δ147 bp) |
| *rnjB* (A336D; G**C**T→G**A**T) | *RS06095* (+A) | *thrS* (TCA)$_{4 \rightarrow 3}$ |
| *RS11745* (G160D; G**G**T→G**A**T) | *RS11745* (Q366*; **C**AA→**T**AA) | *ytxJ* (A)$_{7 \rightarrow 6}$ |
| *RS09765* (G32D; G**G**C→G**A**C) | intergenic (*sarT* ← / → *sarU*) (AT)$_{7 \rightarrow 6}$ | **--** |
| *RS10580* (Δ32 bp) | intergenic (*RS00760* ← / → *RS00765*) (G→A) | **--** |
| *RS12515* (G87V; G**G**T→G**T**T) | **--** | **--** |
| *merR* (W143C; C**G**C→C**A**C) | **--** | **--** |
| *traP* (S145I; A**G**T→A**T**T) | **--** | **--** |
| *RS10790* (A41S; **G**CT→**T**CT) | **--** | **--** |

**Supp. Table 2**: Strains and plasmids used in this study

| **Name** | **Description** | **Source** |
| --- | --- | --- |
| **Strains** | | |
| ***Staphylococcus aureus*** | | |
| JE2 | Plasmid-cured derivative of the USA300 strain, LAC | [1] |
| SB765 | JE2 *azoR** | This study |
| SB418 | JE2 $mntA^{\mathrm{L17I}}$ | This study |
| SB419 | JE2 $mntA^{\mathrm{L60L}}$ | This study |
| SB766 | JE2 *azoR** $mntA^{\mathrm{L17I}}$ | This study |
| SB695 | JE2 Δ*azoR* | This study |
| SB696 | JE2 *azoR** Δ*azoR* | This study |
| SB524 | JE2 Δ*qsrR* | This study |
| NE1884 | JE2 *ndhC*::Tn | [1] |
| NE1801 | JE2 *ndhF*::Tn | [1] |
| SB767 | JE2 Δ*ndhC* | This study |
| SB768 | JE2 *ndhF*::Tn Δ*ndhC* | This study |
| SB703 | JE2 Δ*azoR* Δ*ndhC* *ndhF*::Tn | This study |
| SB769 | JE2 pKK15a | This study |
| SB770 | JE2 pKK15a_*azoR* | This study |
| SB771 | JE2 pKK15a_*azoR** | This study |
| SB772 | JE2 pKK15a_*ndhC* | This study |
| SB773 | JE2 pKK15a_*ndhF* | This study |
| SB774 | JE2 pKK15a_*0339-azo1* | This study |
| SB637 | JE2 pKK15A P_*azoR*-dsRed | This study |
| SB638 | JE2 pKK15A P_*azoR**-dsRed | This study |
| SB778 | *rsbU*::Tn pKK15a P_*azoR*-dsRed | This study |
| SB779 | *rsbU*::Tn pKK15a P_*azoR**-dsRed | This study |
| SB780 | *sarA*::Tn pKK15a P_*azoR*-dsRed | This study |
| SB781 | *sarA*::Tn pKK15a P_*azoR**-dsRed | This study |
| SB782 | *srrB*::Tn pKK15a P_*azoR*-dsRed | This study |
| SB783 | *srrB*::Tn pKK15a P_*azoR**-dsRed | This study |
| ***Pseudomonas aeruginosa*** | | |
| PA14 | Human burn wound isolate | [2] |
| ***Escherichia coli*** | | |
| IM08B | To transfer plasmids into *S. aureus* | [3] |
| **Plasmids** | | |
| pIMAY* | Plasmid for allele-replacement | [4] |
| pKK15a | Plasmid for overexpression | [5] |
| pKM16 | Plasmid encoding dsRed.T3 | [6] |
| pSB787 | pIMAY* $azoR^{T \rightarrow C}$ | This study |
| pSB788 | pIMAY* $mntA^{\mathrm{L17I}}$ | This study |
| pSB789 | pIMAY* $mntA^{\mathrm{L60L}}$ | This study |
| pSB680 | pIMAY* Δ*azoR* | This study |

| | | |
|---|---|---|
| pSB790 | pIMAY* Δ*ndhC* | This study |
| pSB791 | pIMAY* Δ*qsrR* | This study |
| pSB770 | pKK15a_*azoR* | This study |
| pSB771 | pKK15a_*azoR** | This study |
| pSB772 | pKK15a_*ndhC* | This study |
| pSB773 | pKK15a_*ndhF* | This study |
| pSB774 | pKK15a_*0339-azo1* | This study |
| pSB637 | pKK15a P_azoR-dsRed | This study |
| pSB638 | pKK15a P_azoR*-dsRed | This study |

**Supp. Table 3**: Primers used in this study.

| Primer Name | Description | Primer Sequence* |
|---|---|---|
| pIMAY*/Linear.F1 | Linearization of pIMAY* for allelic exchange | GCTTTTGTTCCCTTTAGTGA |
| pIMAY*/Linear.R1 | | CGTCACAGGTATTTATTCGG |
| JE2/azoR.F1 | *azoR* for overexpression | CAAGCAAAGTGACAGGCGATGCTTTGTCATAGTGGCATCC |
| JE2/azoR.R1 | | GCGGTGATTGTTTACCATCAGCTTTCATACATTCCCACCG |
| JE2/azoR/AE.F1 | *azoR** allele from evolved isolate for allelic exchange | TCACTAAAGGGAACAAAAGCATATCACCTGCTTTGACTCG |
| JE2/azoR/AE.R1 | | CCGAATAAATACCTGTGACGGCTTTCATACATTCCCACCG |
| JE2/azoR/Integration.F1 | Primers to verify chromosomal integration and Sanger sequencing | TAATGGGGATTATCGTGACC |
| JE2/azoR/Integration.R1 | | CCTGTATTGCCTGAATATGC |
| JE2/mntA/AE.F1 | L17I or L60L alleles from evolved isolates for allelic exchange | TCACTAAAGGGAACAAAAGCTGCTAAATTGACTTTCCAGC |
| JE2/mntA/AE.R1 | | CCGAATAAATACCTGTGACGCTTTGTTTACCACCAGTACC |
| JE2/mntA/Integration.F1 | Primers to verify chromosomal integration and Sanger sequencing | CTCCACCAACATTTTTAGCC |
| JE2/mntA/Integration.R1 | | AGTTCTACAATCTAGTTGGACG |
| pKK15a/Linear.F1 | Linearization of pKK15a for overexpression of *azoR, ndhC, ndhF,* and *azo1* | TGATGGTAAACAATCACCGC |
| pKK15a/Linear.R1 | | ATCGCCTGTCACTTTGCTTG |
| JE2/ndhC.F1 | Native *ndhC* for overexpression | CAAGCAAAGTGACAGGCGATCACCCGTATTAAATGGTACG |
| JE2/ndhC.R1 | | GCGGTGATTGTTTACCATCAGTATTTATTTCGTTGCTTAGTGTG |
| JE2/ndhF.F1 | Native *ndhF* for overexpression | CAAGCAAAGTGACAGGCGATCATAATCTCCACCTTTTGCC |
| JE2/ndhF.R1 | | GCGGTGATTGTTTACCATCACAAACAAAGCAAATCACTCG |
| JE2/0339-azo1.F1 | Native *azo1* for overexpression | CAAGCAAAGTGACAGGCGATCACAAATGAGTGACTTAGATGC |
| JE2/0339-azo1.R1 | | GCGGTGATTGTTTACCATCACTTTATCGTCGTTCATTGGC |
| JE2/P_azoR.F1 | Native *azoR* promoter for promoter reporter | CAAGCAAAGTGACAGGCGATGCTTTGTCATAGTGGCATCC |
| JE2/P_azoR.R1 | | ACATCTTCTGTATTATCCATTTGAAAATTCTCCTCTGTTTCTG |
| pKM16/dsRed.F1 | Amplification of dsRed.T3 from pKM16 for the *azoR* promoter reporter | AAACAGAGGAGAATTTTCAAATGGATAATACAGAAGATGTTATTAAAGAA |
| pKM16/dsRed.R1 | | GCGGTGATTGTTTACCATCATGTTCTTTCCTGCGTTATCCC |
| JE2/ndhC/Up.F1 | Upstream primers for deletion of *ndhC* | CCGAATAAATACCTGTGACGGAAGGTGAAGTATGAATCCG |
| JE2/ndhC/Up.R1 | | TTTACCTTTTTTGAAATCTTGAGCCATTTAATTTCACC |
| JE2/ndhC/Dn.F2 | | TAAATGGCTCAAGATTTCAAAAAAGGTAAATTCTAGGC |

| | | |
|---|---|---|
| JE2/ndhC/Dn.R2 | Downstream primers for deletion of *ndhC* | TCACTAAAGGGAACAAAAGCATGATACCAACGACATTCGC |
| JE2/ndhC/Integration.F1 | Primers to verify chromosomal integration exchange and Sanger sequencing | ACTAAGGCACTATTACATAACTGGG |
| JE2/ndhC/Integration.R1 | | TTTTCAGCACACGCAAGC |
| JE2/qsrR/Up.F1 | Upstream primers for deletion of *qsrR* | TCACTAAAGGGAACAAAAGCTCTTTAACAACTAAATCATCTCCG |
| JE2/qsrR/Up.R1 | | AGATGATGGAAGTATGTCCGCGTACTGCTAAATAATTACATGACG |
| JE2/qsrR/Dn.F2 | Downstream primers for deletion of *qsrR* | TGTAATTATTTAGCAGTACGCGGACATACTTCCATCATCTTC |
| JE2/qsrR/Dn.R2 | | CCGAATAAATACCTGTGACGCTGATAGAATTGAAGCAGGC |
| JE2/qsrR/Integration.F1 | Primers to verify chromosomal integration and Sanger sequencing | GTTTGTAGGGAAGTTCCACG |
| JE2/qsrR/Integration.R1 | | GGAGCTAATATTAAGGGAGCG |
| JE2/azoR/qPCR.F1 | Primers for qRT-PCR of *azoR* | TGGAACCTTTCTTTCCCACCTGTAG |
| JE2/azoR/qPCR.R1 | | AACCTTGTGGTCCTTCAGCAGAATA |
| JE2/dnaN/qPCR.F1 | Primers for qRT-PCR of *dnaN* | CACCTCAGAAACACGCCCAGTA |
| JE2/dnaN/qPCR.R1 | | TTCTTACAGCCAAGCGGTGTGA |
| Kpt365_delazoR_US_F | Upstream primers for deletion of *azoR* | TTTAAAAAGTTTTTGCCATTTGAAAATTCTC |
| Kpt366_delazoR_US_R | | TATCGATAAGCTTGATATCGCTTCATTCTTTGAAAATGTAAATG |
| Kpt367_delazoR_DS_F | Downstream primers for deletion of *azoR* | TGGAGCTCCACCGCGGTGGCCATTGCTATTTAAAATGCTTGTTAAATC |
| Kpt367_delazoR_DS_R | | AATGGCAAAAACTTTTTAAATTTTTAGTTACACTGTG |
| NTML/Upstream2.F | Transposon primer (forward) | AAAGCATTGAACACCATAACCG |
| NTML/Buster2.R | Transposon primer (reverse) | GCCAACCTGTTACTAGACCG |
| JE2/*azoR*/NTML.F1 | Screening of *azoR* transposon insertion | TGTACCTTTTGGCAATGC |
| JE2/*mntA*/NTML.R1 | Screening of *mntA* transposon insertion | ATCGCCATTATTCGTAAGGATTGCC |
| JE2/*ndhC*/NTML.R1 | Screening of *ndhC* transposon insertion | AAACGCTGAACAGTCACC |
| JE2/*ndhF*/NTML.F1 | Screening of *ndhF* transposon insertion | CGCATGTGGTAAATCAGC |

| | | |
|---|---|---|
| JE2/*menD*/NTML.F1 | Screening of *menD* transposon insertion | GCAGCAGCGAATTATACG |
| JE2/*hemB*/NTML.R1 | Screening of *hemB* transposon insertion | TTTGTTGCTGAAATTCGTCG |
| JE2/*sdhA*/NTML.R1 | Screening of *sdhA* transposon insertion | TGGTAAACAATGGAAGCCGC |
| JE2/*pdhA*/NTML.F1 | Screening of *pdhA* transposon insertion | ATTTCAACACCAAGAAGCAAGC |
| JE2/*cydB*/NTML.F1 | Screening of *cydB* transposon insertion | ATCATGTATGGGGTAAGTGG |
| JE2/*qoxB*/NTML.F1 | Screening of *qoxB* transposon insertion | GCTAACGCTACTGTTAAAGG |
| JE2/*fdh*/NTML.R1 | Screening of *fdh* transposon insertion | AACTTTTGCGTCGTTTTTGC |
| JE2/*mqo*/NTML.F1 | Screening of *mqo* transposon insertion | TAACATTCCCCACAAGAAGC |
| JE2/*sarA*/NTML.F1 | Screening of *sarA* transposon insertion | AAAAGCTAATACATGCACGG |
| JE2/*rsbU*/NTML.R1 | Screening of *rsbU* transposon insertion | GTATAACGCCGTGAGAGG |
| JE2/*srrB*/NTML.R1 | Screening of *srrB* transposon insertion | CCACGTCTTAATTGACGTGG |

*Underlined sequences indicate regions of homology for Gibson assembly or overlap extension PCR.

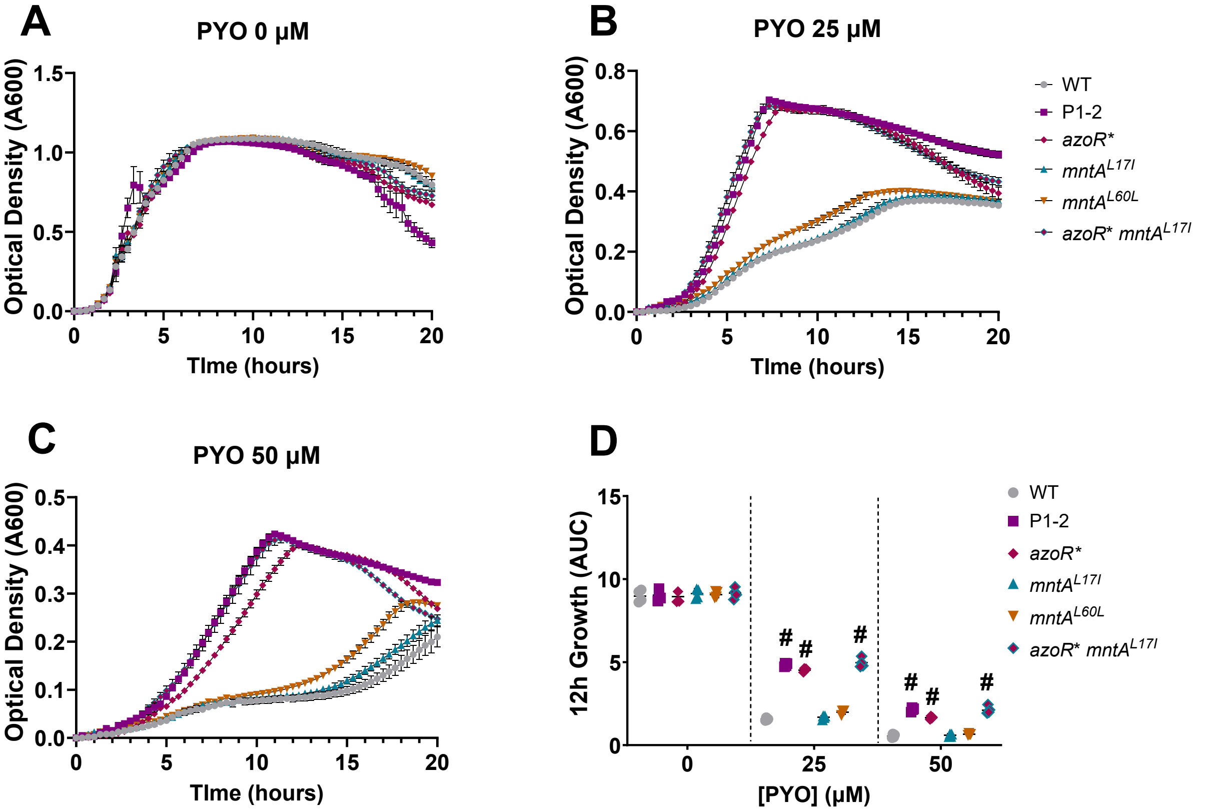

**SFig 1. The *azoR** mutation alone, but not the evolved *mntA* alleles, confers resistance to PYO**. (**A-C**) Growth (measured as $OD_{600}$) over time of the indicated strains in PYO and a DMSO control. Data shown are the mean ± standard error of three biological replicates. (**D**) Total growth (measured as the AUC over 12 hours of growth) of the replicates shown in panels **A-C**. Significance is indicated for comparisons to the WT control within each concentration of PYO as determined by a one-way ANOVA using Tukey’s correction for multiple comparisons (# ***P*** < 0.0001).

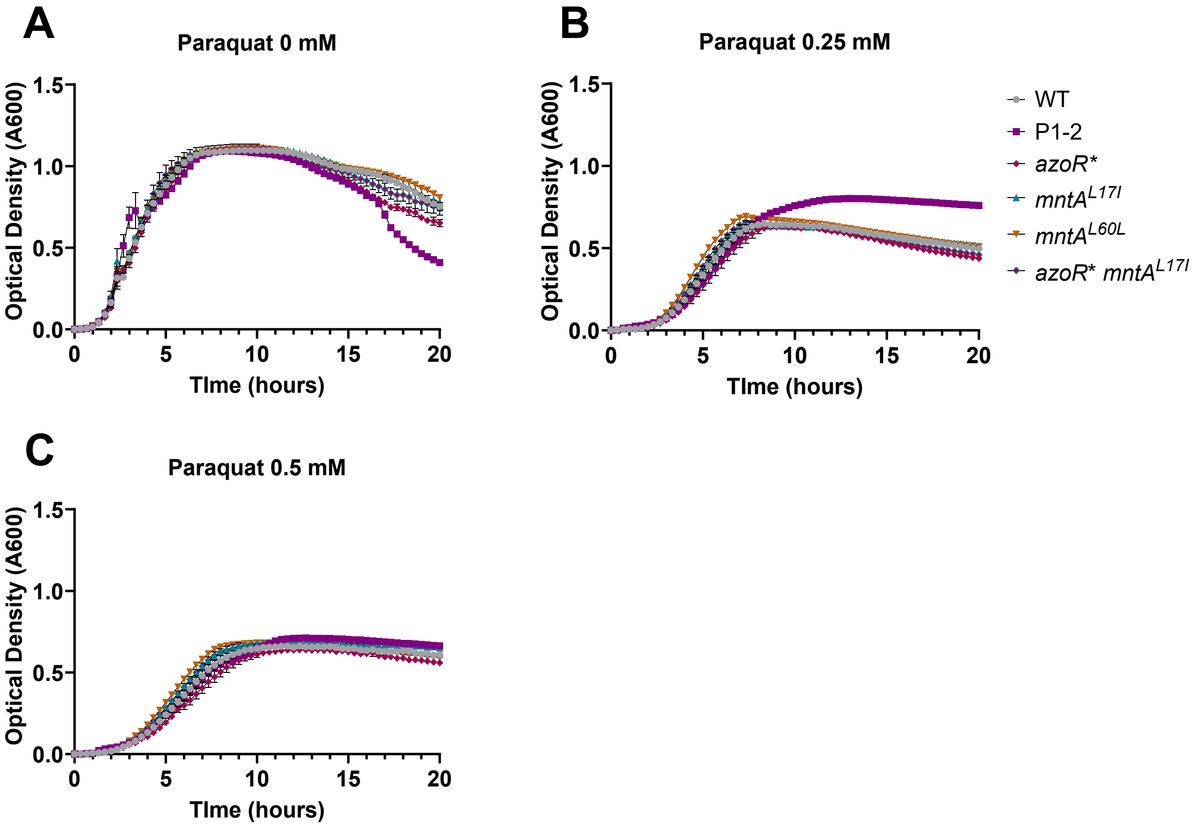

**SFig 2. The *azoR** and evolved *mntA* mutations do not confer resistance to paraquat**. (**A-C**) Growth (measured as $OD_{600}$) over time of the indicated strains in paraquat or a water control. Data shown are the mean ± standard error of three biological replicates.

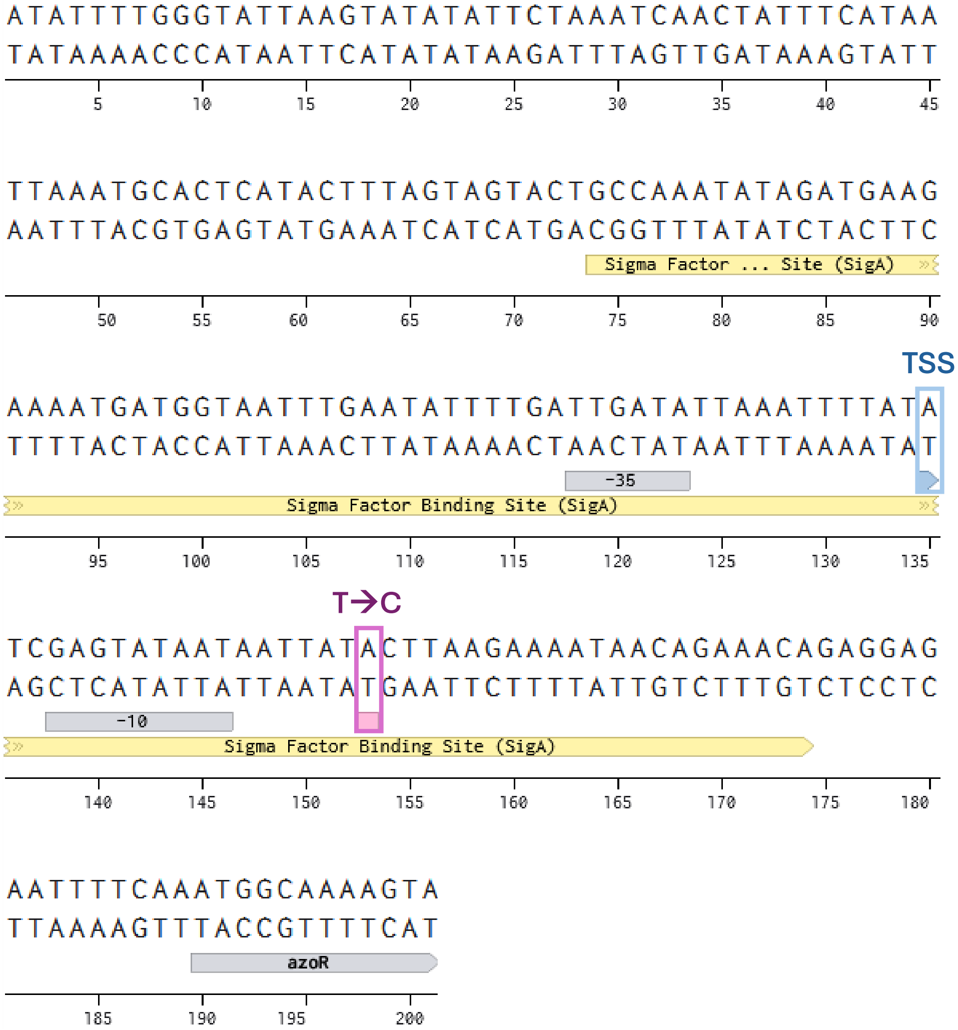

**SFig 3**: Upstream region of *azoR* annotated with genomic features. An experimentally identified $\sigma^A$ binding site is delineated by the yellow bar. The transcription start site (TSS) is indicated by the blue box and text. Predicted -10 and -35 regions are indicated in gray. The site of the *azoR** mutation (T → C) is indicated by the purple box and text. Predicted features were annotated based on Mäder et al[7] and BPROM[8].

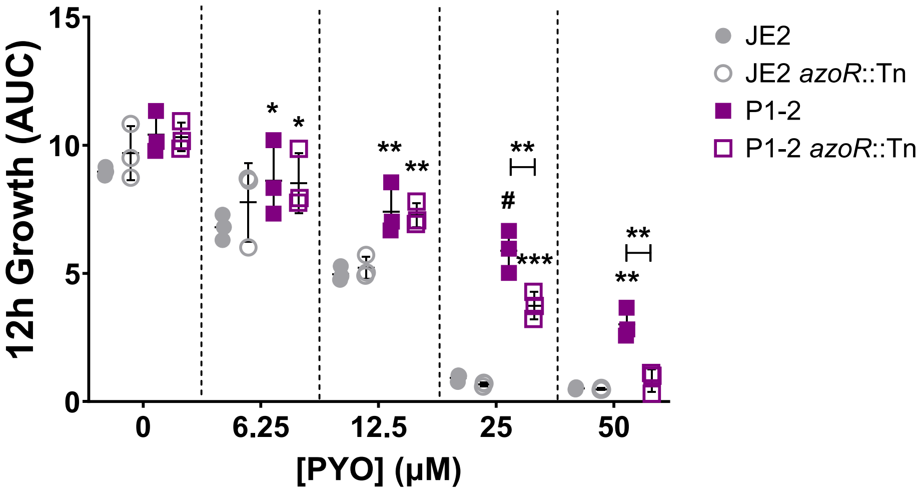

**SFig 4. Transposon mutagenesis of *azoR* abrogates PYO resistance in the P1-2 evolved isolate**. Total growth after 12 hours (measured as the area under the curve (AUC)) of WT and P1-2 backgrounds with and without transduction of a transposon insertion in *azoR*. Data shown are the mean ± standard deviation of three biological replicates. Significance is shown for comparison to the WT parent within each PYO concentration or for the indicated comparisons as determined by a one-way ANOVA using Tukey’s correction for multiple comparisons (* $\boldsymbol{P} < 0.05$, ** $\boldsymbol{P} < 0.01$, *** $\boldsymbol{P} < 0.001$, # $\boldsymbol{P} < 0.0001$).

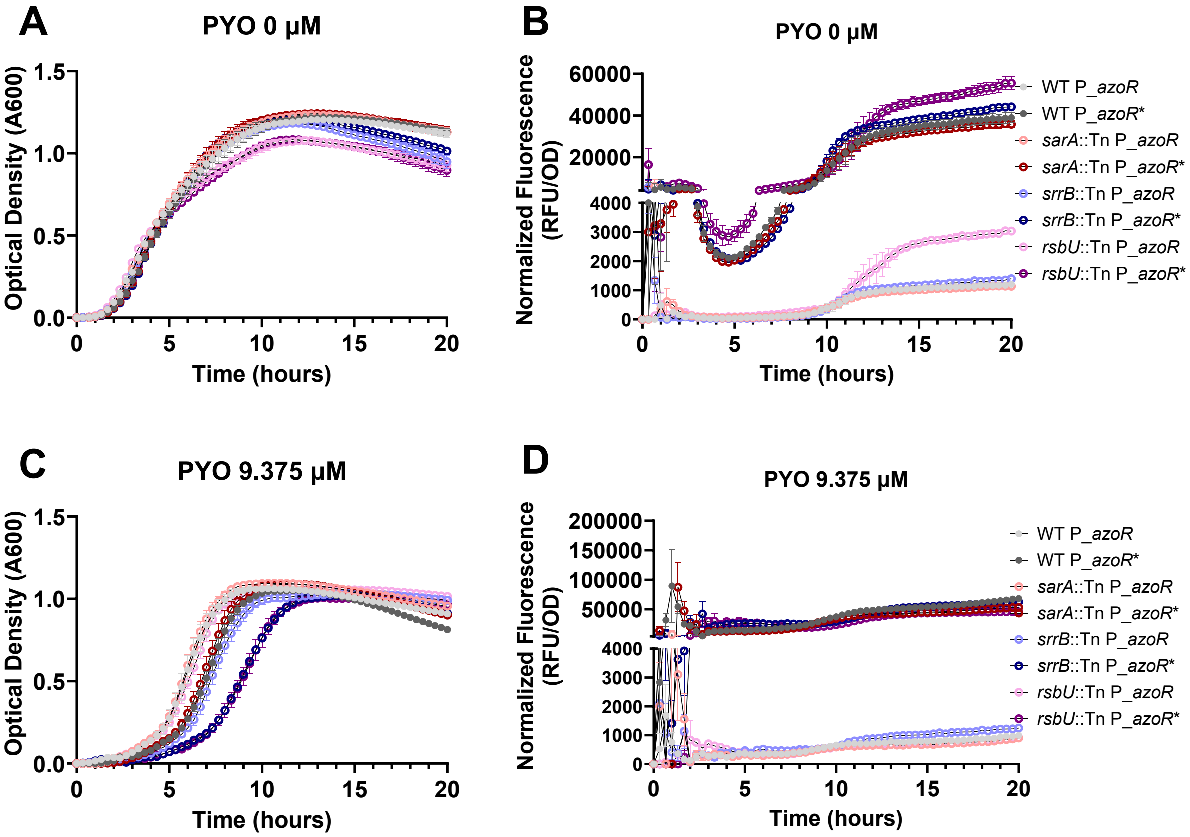

**SFig 5. In the absence of PYO, *azoR* promoter activity is repressed by *rsbU***. (**A, C**) Growth (measured as $OD_{600}$) over time of the indicated strains in PYO or a DMSO control. Data shown are the mean ± standard error of three biological replicates. (**B, D**) Normalized fluorescence (quantified as fluorescence/$OD_{600}$) of the indicated strains expressing *P_azoR*-dsRed or *P_azoR**-dsRed. Data shown are the mean ± standard error of three biological replicates.

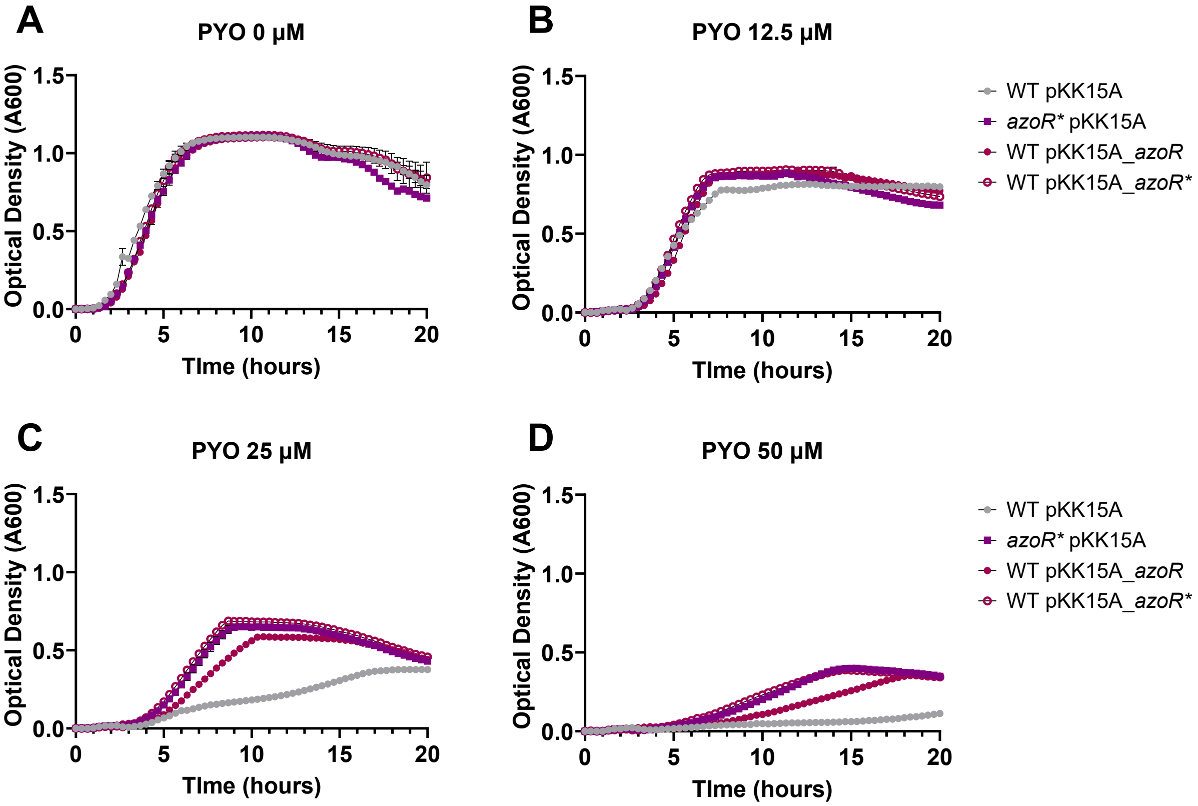

**SFig 6. Overexpression of *azoR* confers PYO resistance**. (**A-D**) Growth (measured as $OD_{600}$) over time of the WT or *azoR** mutant carrying an empty pKK15a vector or WT containing pKK15a expressing *azoR* under the WT *azoR* or *azoR** promoters, in PYO or a DMSO control (for data shown in **Fig. 2C**). Data shown are the mean ± standard error of three biological replicates.

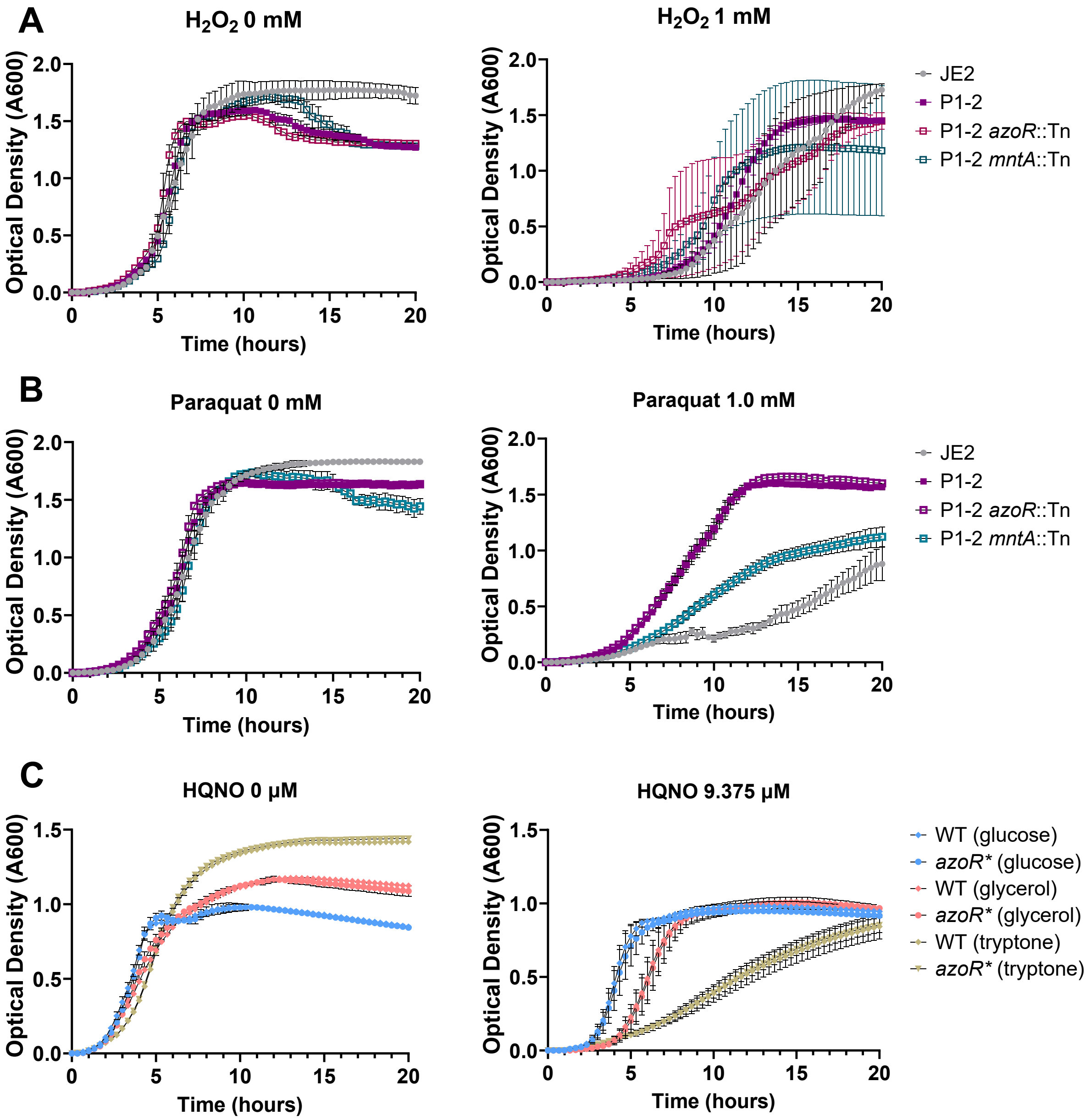

**SFig 7. *azoR* is not required for resistance to hydrogen peroxide, superoxide, or HQNO**. Growth (measured as $OD_{600}$) over time of the indicated strains in (**A**) a water control (left) or 1 mM $H_2O_2$ (right), (**B**) a water control (left) or 1.0 mM paraquat (right), and (**C**) a water control (left) or 9.375 µM HQNO (right) grown with glucose, glycerol, or tryptone as the primary carbon source. (**A-C**) Data shown are the mean ± standard error of three biological replicates.

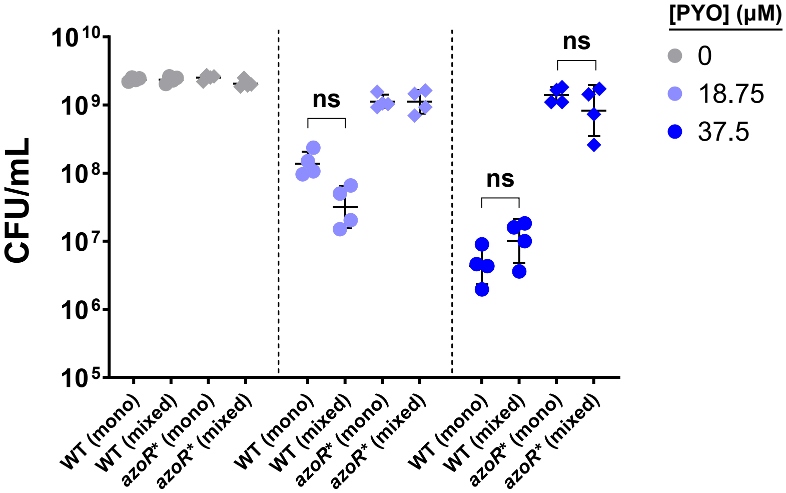

**SFig 8. In the presence of PYO, the *azoR** mutant does not confer cross-protection to the WT in mixed cultures**. Colony forming units (CFU) of mono- and mixed-cultured WT and *azoR** mutant strains after 20 hours of growth in the indicated concentration of PYO or a DMSO control. Data shown are the geometric mean ± geometric standard deviation of four biological replicates. Significance is shown for the indicated comparisons as determined by a two-way ANOVA on log-transformed data using Tukey’s correction for multiple comparisons.

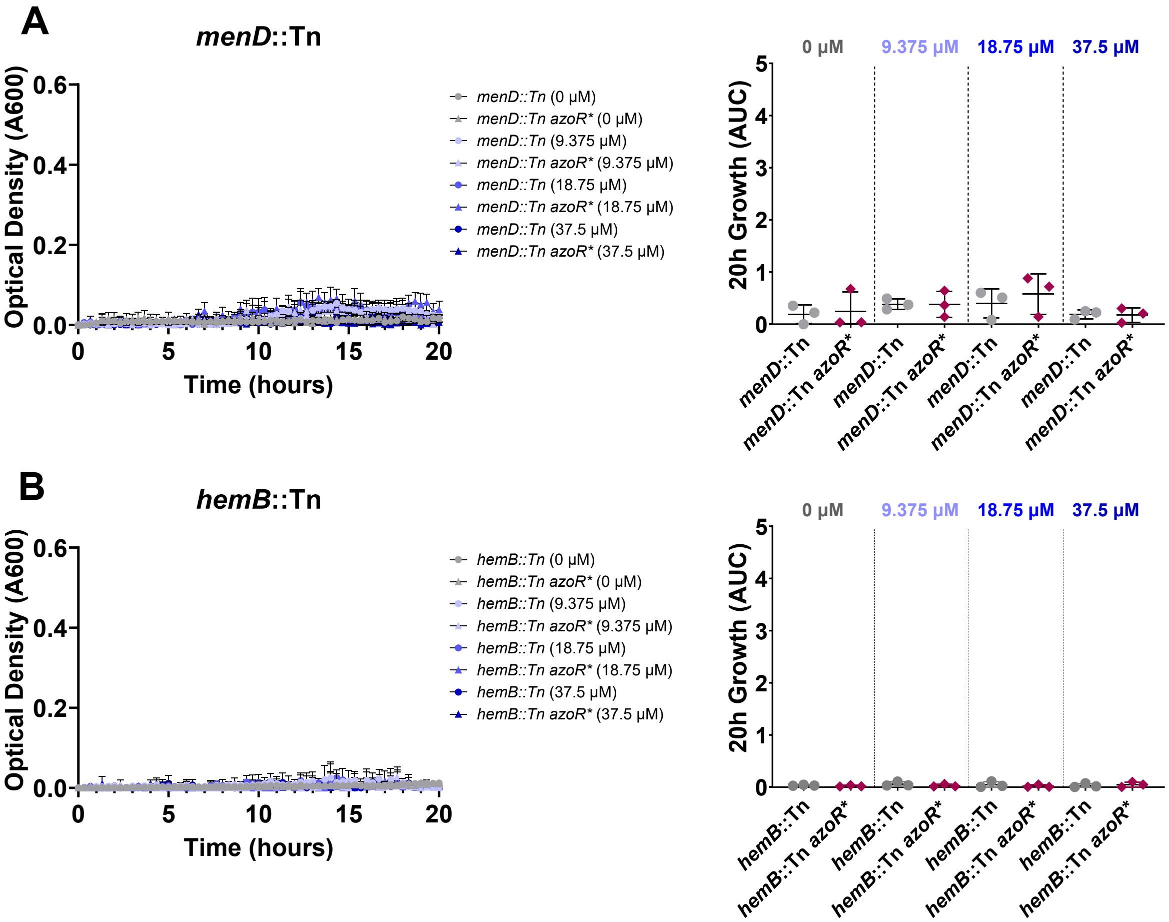

**SFig 9. Respiration-deficient *menD*::Tn and *hemB*::Tn mutants are not capable of significant growth in the presence of glycerol**. (**A, B**) Growth (measured as $OD_{600}$) over time (left) and corresponding total growth (measured as the AUC over 20 hours of growth) (right) for the indicated strains and PYO concentrations in M63T + glycerol. Data shown are (left) the mean ± standard error from three biological replicates and (right) the mean ± standard deviation of the replicates shown on the left. (**A, B**) No comparisons between the total growth (AUC) values were significant as determined by a one-way ANOVA using Tukey’s correction for multiple comparisons.

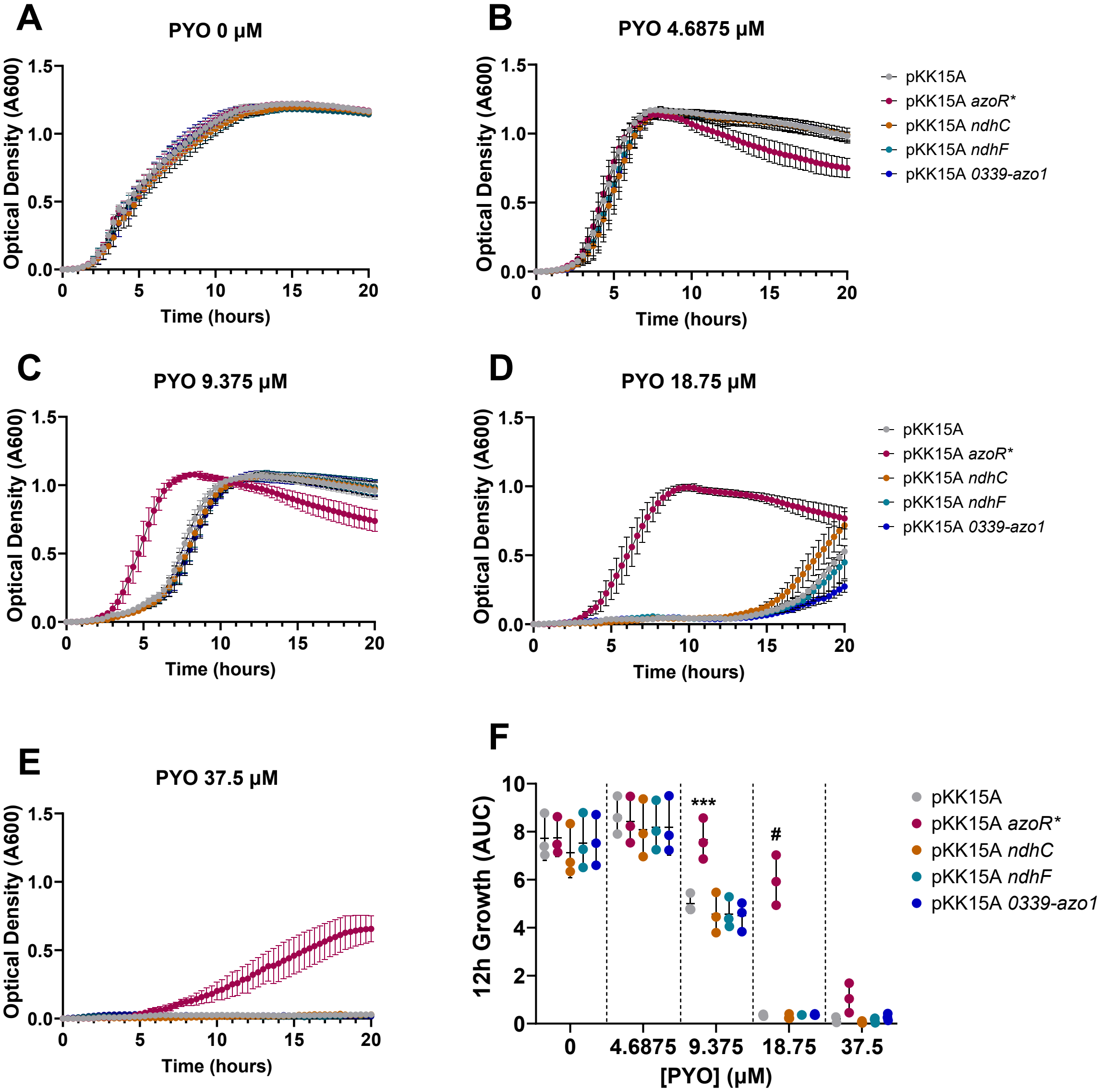

**SFig 10. Overexpression of *ndhC, ndhF,* or *azo1* does not confer PYO resistance in glycerol**. (**A-E**) Growth (measured as $OD_{600}$) over time of the WT carrying the indicated pKK15a plasmid construct. Data shown are the mean ± standard error from three biological replicates. (**F**) Corresponding total growth (measured as the AUC over 12 hours of growth) for data shown in **A-E**. Data shown are the mean ± standard deviation of the replicates shown in **A-E**. Significance is indicated for comparisons to the respective empty vector control (gray) within each concentration of PYO as determined by a two-way ANOVA using Tukey’s correction for multiple comparisons (*** $P < 0.001$, # $P < 0.0001$).

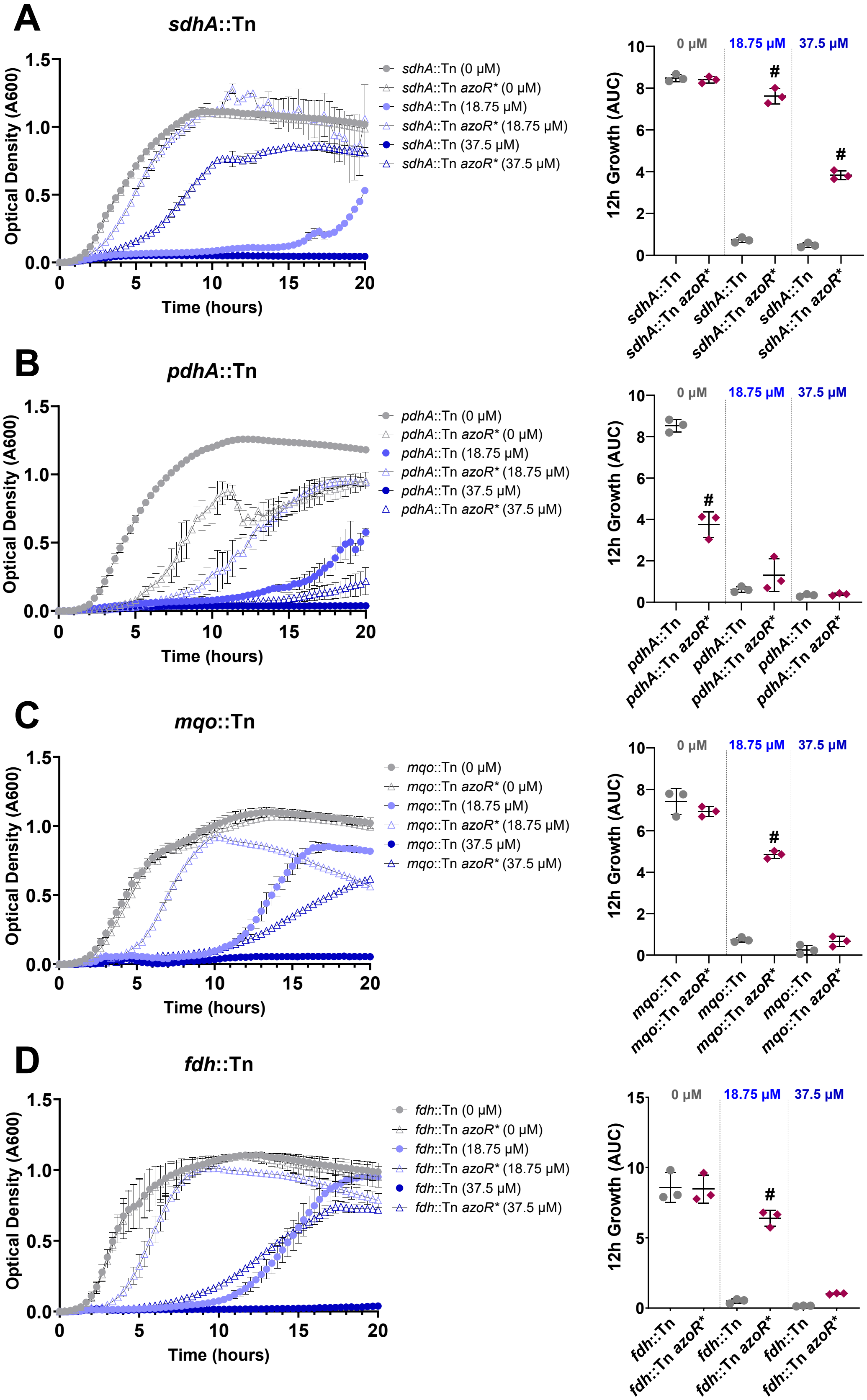

A
sdhA::Tn
Optical Density (A600)
1.5
1.0
0.5
0.0
0 5 10 15 20
Time (hours)
sdhA::Tn (0 µM)
sdhA::Tn azoR* (0 µM)
sdhA::Tn (18.75 µM)
sdhA::Tn azoR* (18.75 µM)
sdhA::Tn (37.5 µM)
sdhA::Tn azoR* (37.5 µM)
12h Growth (AUC)
10
8
6
4
2
0
0 µM
18.75 µM
37.5 µM
#
#
sdhA::Tn
sdhA::Tn azoR*
sdhA::Tn
sdhA::Tn azoR*
sdhA::Tn
sdhA::Tn azoR*
B
pdhA::Tn
Optical Density (A600)
1.5
1.0
0.5
0.0
0 5 10 15 20
Time (hours)
pdhA::Tn (0 µM)
pdhA::Tn azoR* (0 µM)
pdhA::Tn (18.75 µM)
pdhA::Tn azoR* (18.75 µM)
pdhA::Tn (37.5 µM)
pdhA::Tn azoR* (37.5 µM)
12h Growth (AUC)
10
8
6
4
2
0
0 µM
18.75 µM
37.5 µM
#
pdhA::Tn
pdhA::Tn azoR*
pdhA::Tn
pdhA::Tn azoR*
pdhA::Tn
pdhA::Tn azoR*
C
mqo::Tn
Optical Density (A600)
1.5
1.0
0.5
0.0
0 5 10 15 20
Time (hours)
mqo::Tn (0 µM)
mqo::Tn azoR* (0 µM)
mqo::Tn (18.75 µM)
mqo::Tn azoR* (18.75 µM)
mqo::Tn (37.5 µM)
mqo::Tn azoR* (37.5 µM)
12h Growth (AUC)
10
8
6
4
2
0
0 µM
18.75 µM
37.5 µM
#
mqo::Tn
mqo::Tn azoR*
mqo::Tn
mqo::Tn azoR*
mqo::Tn
mqo::Tn azoR*
D
fdh::Tn
Optical Density (A600)
1.5
1.0
0.5
0.0
0 5 10 15 20
Time (hours)
fdh::Tn (0 µM)
fdh::Tn azoR* (0 µM)
fdh::Tn (18.75 µM)
fdh::Tn azoR* (18.75 µM)
fdh::Tn (37.5 µM)
fdh::Tn azoR* (37.5 µM)
12h Growth (AUC)
15
10
5
0
0 µM
18.75 µM
37.5 µM
#
fdh::Tn
fdh::Tn azoR*
fdh::Tn
fdh::Tn azoR*
fdh::Tn
fdh::Tn azoR*

**SFig 11. Individual TCA cycle components are not required for *azoR**-mediated PYO resistance**. (**A-D**) Growth (measured as $OD_{600}$) over time (left) and total growth (measured as the AUC over 12 hours of growth) (right) of the indicated TCA cycle enzyme mutants with or without the *azoR** mutation. Data shown are the (left) mean ± standard error of three biological replicates or (right) mean ± standard deviation of the replicates shown on the left. Significance is indicated for comparisons to the parental strain within each concentration of PYO as determined by a one-way ANOVA using Šidák’s correction for multiple comparisons (** $P < 0.01$, # $P < 0.0001$).

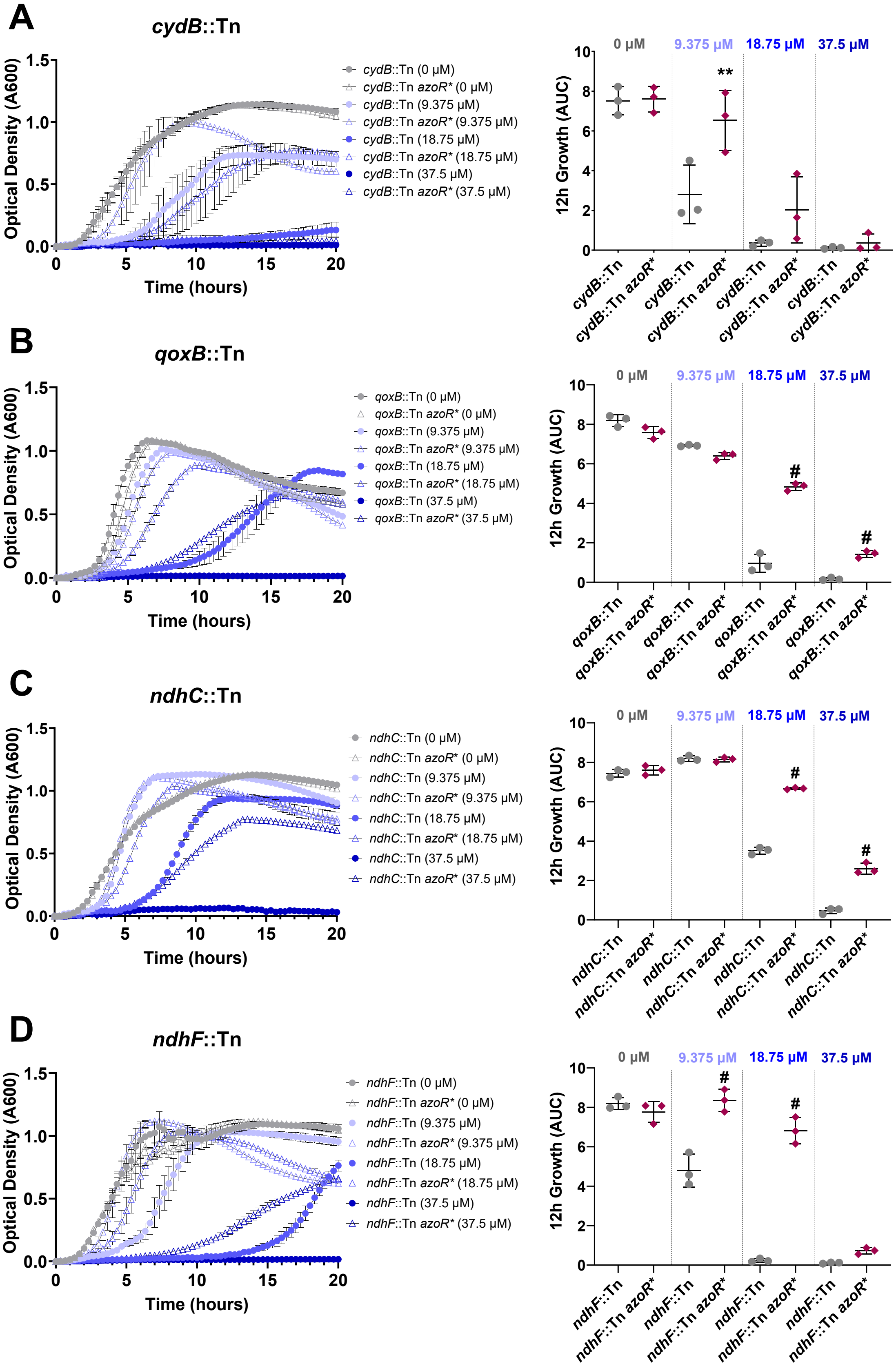

A
cydB::Tn
Optical Density (A600)
1.5
1.0
0.5
0.0
0 5 10 15 20
Time (hours)
cydB::Tn (0 µM)
cydB::Tn azoR* (0 µM)
cydB::Tn (9.375 µM)
cydB::Tn azoR* (9.375 µM)
cydB::Tn (18.75 µM)
cydB::Tn azoR* (18.75 µM)
cydB::Tn (37.5 µM)
cydB::Tn azoR* (37.5 µM)
12h Growth (AUC)
10
8
6
4
2
0
0 µM
9.375 µM
18.75 µM
37.5 µM
**
cydB::Tn
cydB::Tn azoR*
cydB::Tn
cydB::Tn azoR*
cydB::Tn
cydB::Tn azoR*
cydB::Tn
cydB::Tn azoR*
B
qoxB::Tn
Optical Density (A600)
1.5
1.0
0.5
0.0
0 5 10 15 20
Time (hours)
qoxB::Tn (0 µM)
qoxB::Tn azoR* (0 µM)
qoxB::Tn (9.375 µM)
qoxB::Tn azoR* (9.375 µM)
qoxB::Tn (18.75 µM)
qoxB::Tn azoR* (18.75 µM)
qoxB::Tn (37.5 µM)
qoxB::Tn azoR* (37.5 µM)
12h Growth (AUC)
10
8
6
4
2
0
0 µM
9.375 µM
18.75 µM
37.5 µM
#
#
qoxB::Tn
qoxB::Tn azoR*
qoxB::Tn
qoxB::Tn azoR*
qoxB::Tn
qoxB::Tn azoR*
qoxB::Tn
qoxB::Tn azoR*
C
ndhC::Tn
Optical Density (A600)
1.5
1.0
0.5
0.0
0 5 10 15 20
Time (hours)
ndhC::Tn (0 µM)
ndhC::Tn azoR* (0 µM)
ndhC::Tn (9.375 µM)
ndhC::Tn azoR* (9.375 µM)
ndhC::Tn (18.75 µM)
ndhC::Tn azoR* (18.75 µM)
ndhC::Tn (37.5 µM)
ndhC::Tn azoR* (37.5 µM)
12h Growth (AUC)
10
8
6
4
2
0
0 µM
9.375 µM
18.75 µM
37.5 µM
#
#
ndhC::Tn
ndhC::Tn azoR*
ndhC::Tn
ndhC::Tn azoR*
ndhC::Tn
ndhC::Tn azoR*
ndhC::Tn
ndhC::Tn azoR*
D
ndhF::Tn
Optical Density (A600)
1.5
1.0
0.5
0.0
0 5 10 15 20
Time (hours)
ndhF::Tn (0 µM)
ndhF::Tn azoR* (0 µM)
ndhF::Tn (9.375 µM)
ndhF::Tn azoR* (9.375 µM)
ndhF::Tn (18.75 µM)
ndhF::Tn azoR* (18.75 µM)
ndhF::Tn (37.5 µM)
ndhF::Tn azoR* (37.5 µM)
12h Growth (AUC)
10
8
6
4
2
0
0 µM
9.375 µM
18.75 µM
37.5 µM
#
#
ndhF::Tn
ndhF::Tn azoR*
ndhF::Tn
ndhF::Tn azoR*
ndhF::Tn
ndhF::Tn azoR*
ndhF::Tn
ndhF::Tn azoR*

89

**SFig 12. Neither cytochromes nor NADH dehydrogenases are individually required for *azoR**-mediated PYO resistance**. (**A-D**) Growth (measured as $OD_{600}$) over time (left) and total growth (measured as the AUC over 12 hours of growth) (right) of the indicated individual cytochrome and NADH dehydrogenase mutants with or without the *azoR**mutation. Data shown are the (left) mean ± standard error of three biological replicates or (right) mean ± standard deviation of the replicates shown on the left. Significance is indicated for comparisons to the parental strain within each concentration of PYO as determined by a one-way ANOVA using Šidák’s correction for multiple comparisons (** $P < 0.01$, # $P < 0.0001$).

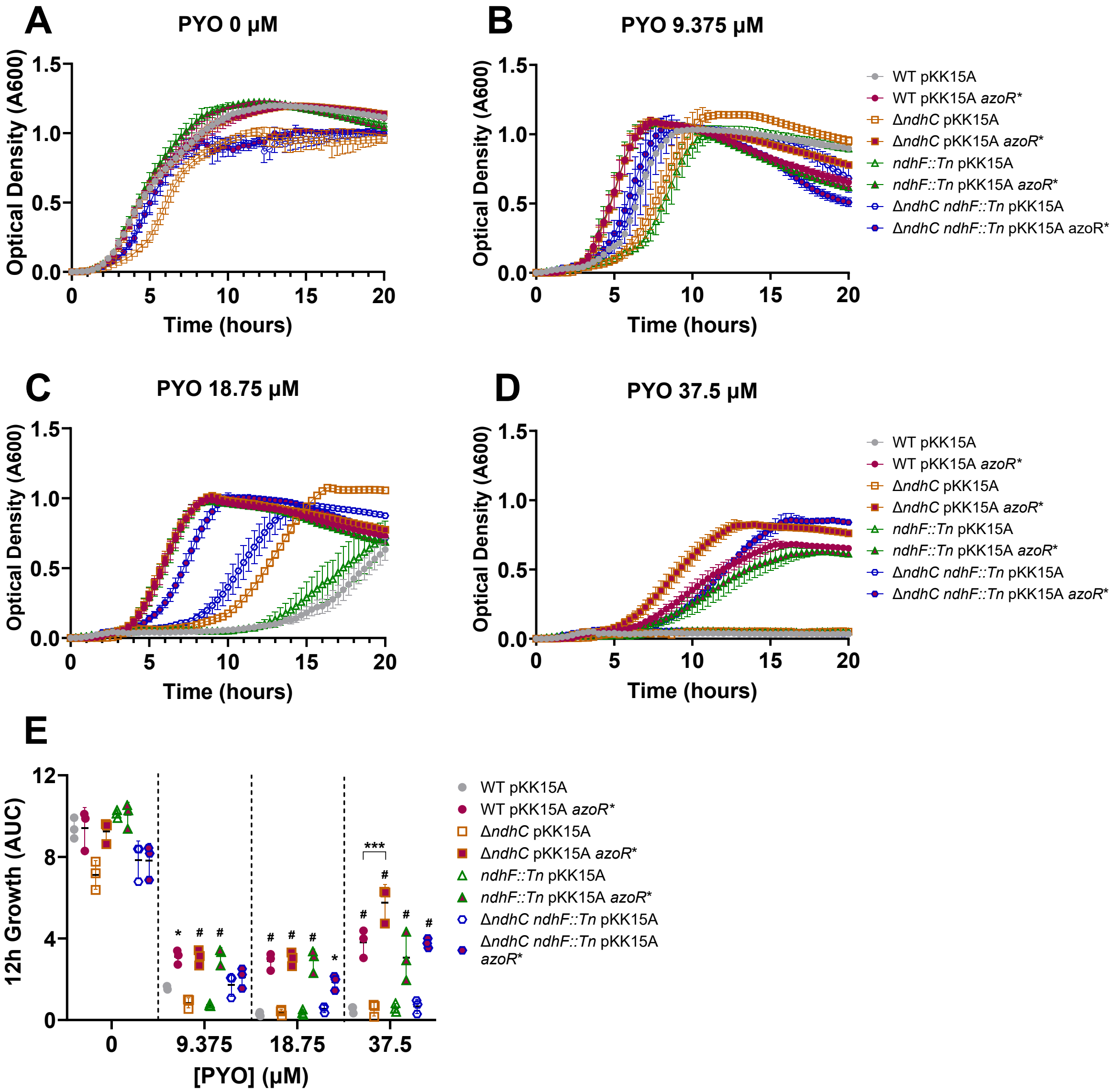

**SFig 13. Overexpression of *azoR** mediates PYO resistance in the absence of both NADH dehydrogenases**. (**A-D**) Growth (measured as $OD_{600}$) over time and (**E**) total growth (measured as the AUC over 12 hours of growth) of WT and NADH dehydrogenase mutants overexpressing *azoR** on pKK15a. Data shown are the (**A-D**) mean ± standard error or (**E**) mean ± standard deviation from three biological replicates. Significance is indicated for comparisons to the resepective WT pKK15a within each PYO concentration or for the indicated comparison as determined by a two-way ANOVA using Tukey’s correction for multiple comparisons (* $P < 0.05$, *** $P < 0.001$, # $P < 0.0001$).

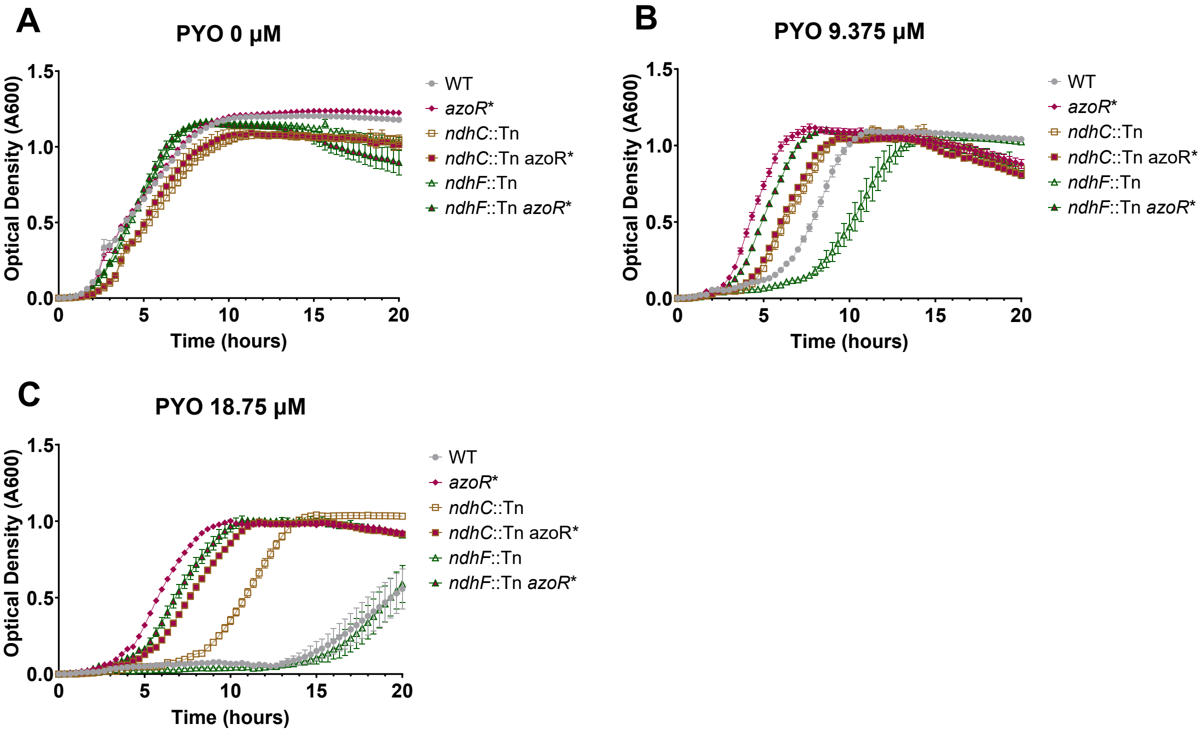

**SFig 14. An *ndhC* mutant shows PYO resistance**. Growth (measured as $OD_{600}$) over time of the WT, the *azoR** mutant, and canonical NADH dehydrogenase mutants with or without an *azoR** mutation with glycerol used as the carbon source (for data shown in **Fig. 3C**). Data shown are the mean ± standard error from three biological replicates.

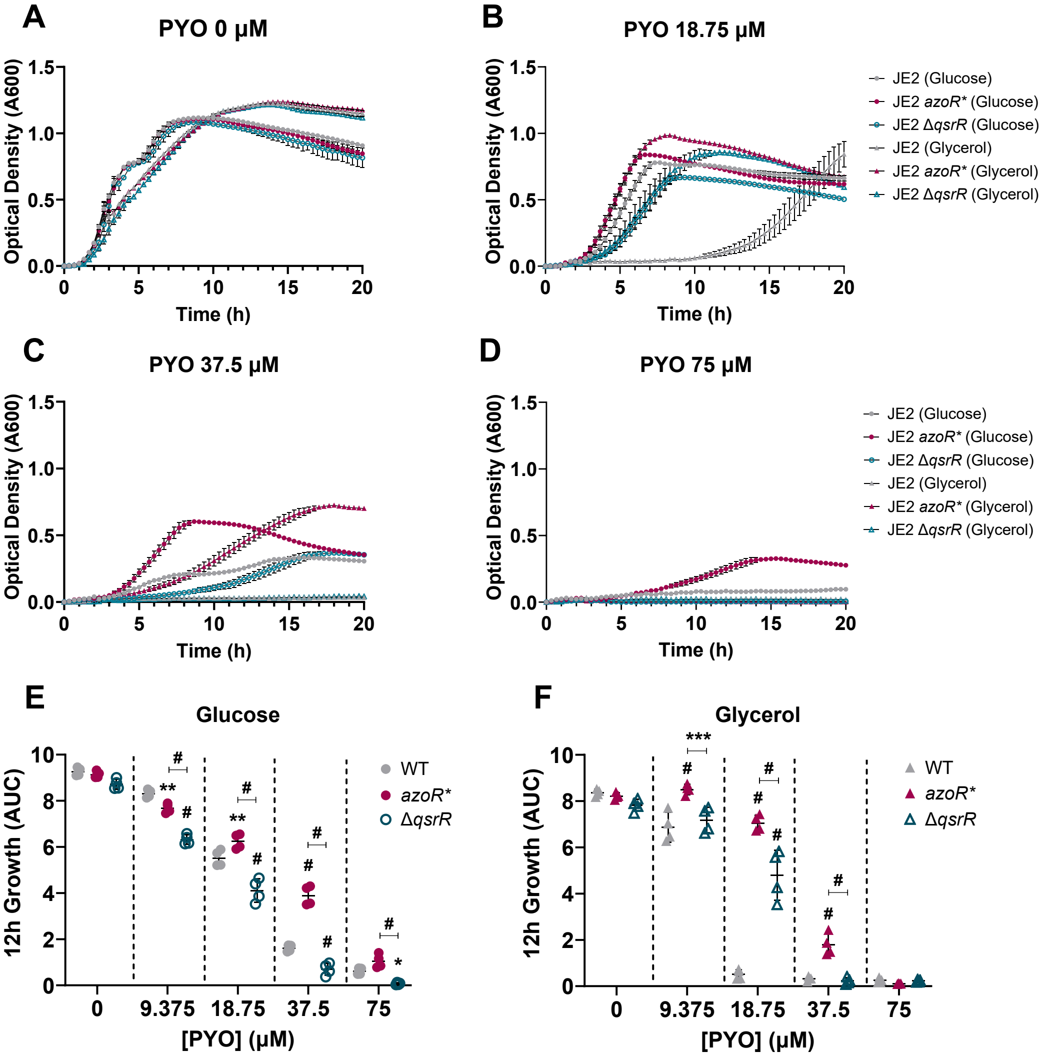

**SFig 15. A Δ*qsrR* mutant confers partial resistance to PYO when grown in glycerol, but not glucose**. (**A-D**) Growth (measured as $OD_{600}$) over time of the indicated strains grown with glucose (circles) or glycerol (triangles) as the sole carbon source. Data shown are the mean ± standard error of four biological replicates. (**E-F**) Corresponding total growth (measured as the AUC over 12 hours of growth) of strains grown in (**E)** glucose or (**F)** glycerol. Data shown are the mean ± standard deviation of the replicates shown in **A-D**. Significance is indicated for comparisons to the respective WT within each concentration of PYO or for the indicated comparisons as determined by a two-way ANOVA using Tukey’s correction for multiple comparisons (* $P < 0.05$, ** $P < 0.01$, *** $P < 0.001$, # $P < 0.0001$).

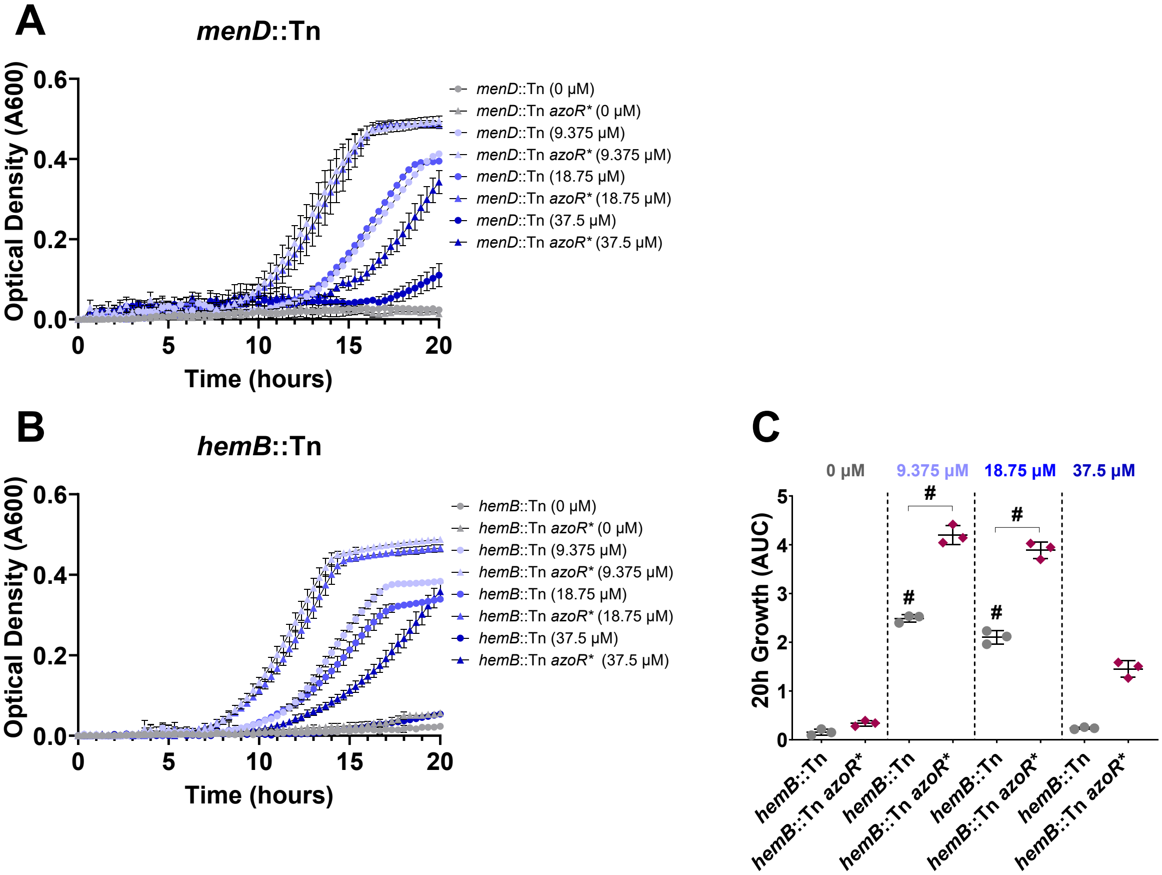

**SFig 16. PYO alone, and in combination with *azoR*,* enhances growth of respiration-deficient *menD*::Tn and *hemB*::Tn mutants of *S. aureus*.** (**A, B**) Growth (measured as $OD_{600}$) over time and (**C**) corresponding total growth (measured as the AUC over 20 hours of growth) of the data shown in **B**. Total growth for data shown in **A** is in **Fig. 3D**. Data shown are (**A, B**) the mean ± standard error from three biological replicates and (**C**) the mean ± standard deviation of the replicates shown in **B**. Significance is indicated for comparison to the parent strain in 0 µM PYO or for the indicated comparisons as determined by a one-way ANOVA using Tukey's correction for multiple comparisons (# $P < 0.0001$).

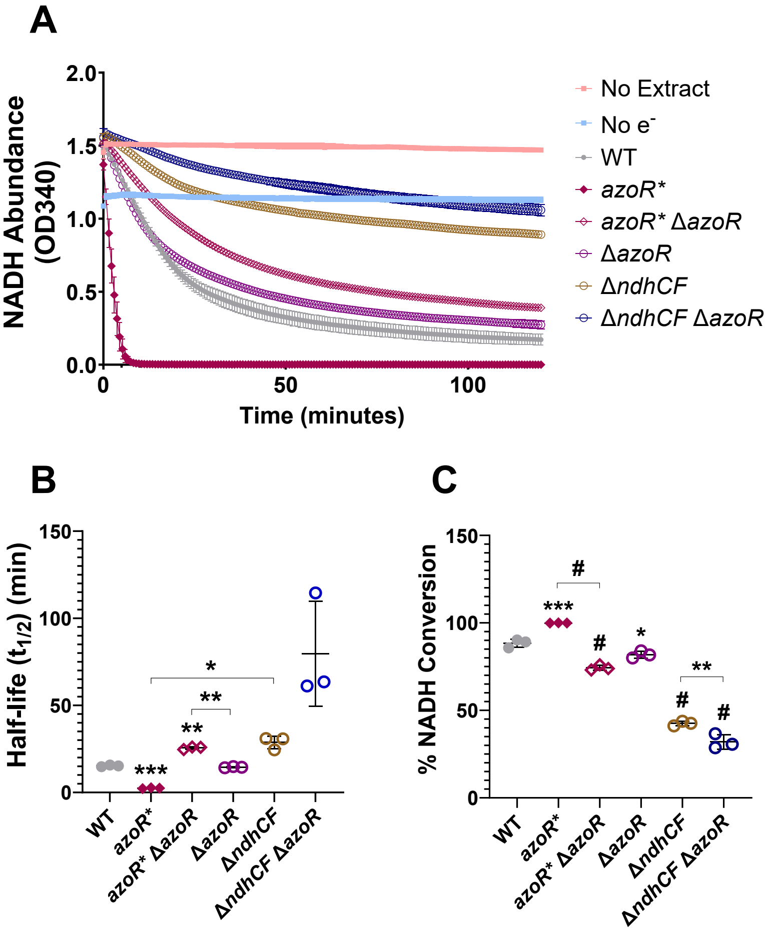

**SFig 17. Deletion of *azoR* decreases total NADH conversion in the WT and Δ*ndhCF* backgrounds**. (**A**) Conversion of NADH to $NAD^+$ (measured as loss of $OD_{340}$ over time) using menadione as the electron acceptor. (**B**) Half-life ($t_{1/2}$) of the reaction (time to 50% conversion) as determined by interpolating a standard curve (sigmoidal, 4PL) onto the replicates from **A**. (**C**) Percentage of initial NADH converted (determined from the respective $OD_{340}$ values). (**A-C**) Data shown are the mean ± standard deviation from three biological replicates. Significance is indicated for comparisons to the WT or for the indicated comparisons as determined by a (**B**) Brown-Forsythe and Welch ANOVA test using Dunnett’s T3 correction for multiple comparisons or (**C**) one-way ANOVA using Tukey’s correction for multiple comparisons (* $P < 0.05$, ** $P < 0.01$, *** $P < 0.001$, # $P < 0.0001$).

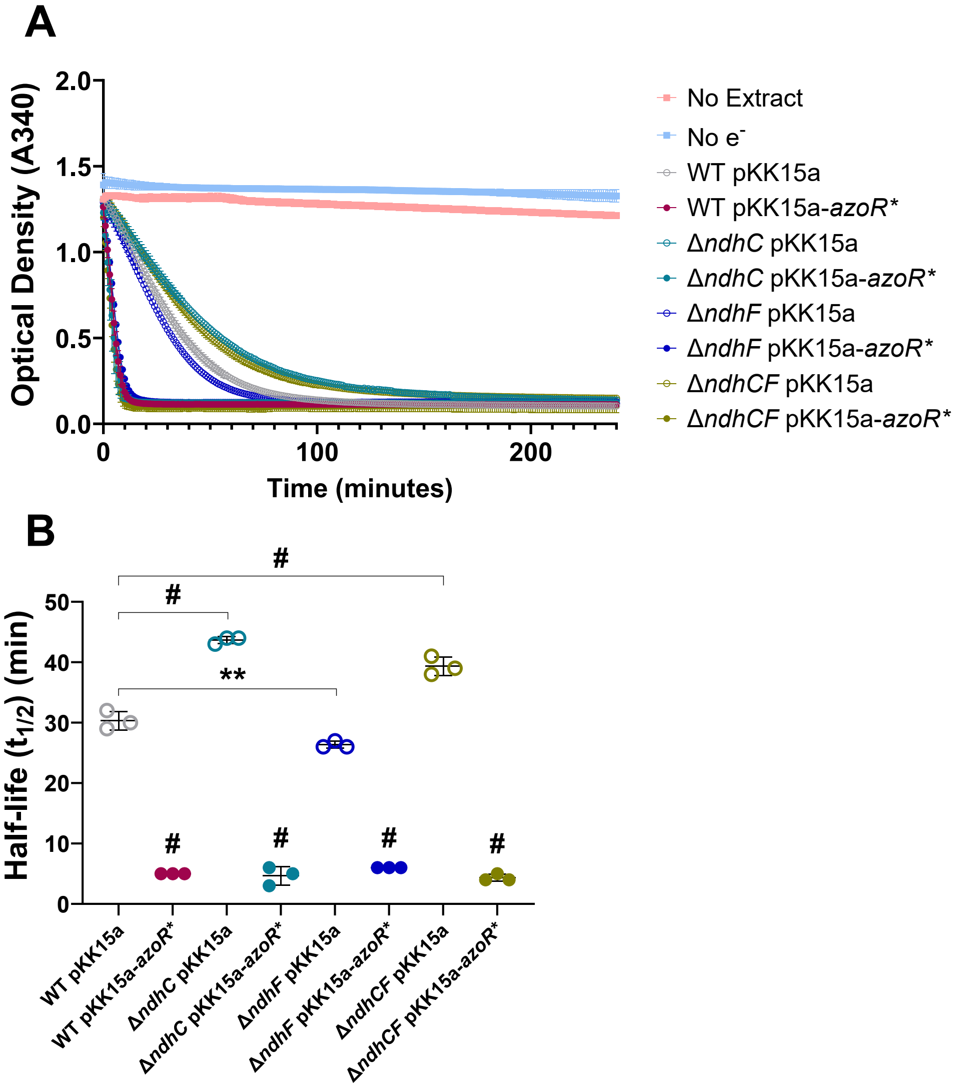

**SFig 18. *azoR* overexpression mediates NADH conversion in the absence of native NADH dehydrogenases**. (**A**) Conversion of NADH to $NAD^+$ (measured as loss of $OD_{340}$ over time) using menadione as the electron acceptor and cell extracts from *S. aureus* strain Newman and the indicated isogenic mutants. (**B**) Half-life ($t_{1/2}$) (time to 50% conversion) as determined by interpolating a standard curve (sigmoidal, 4PL) onto replicates from **A**. (**A, B**) Data shown are the mean ± standard deviation of three biological replicates. Significance is indicated for comparisons to the parental pKK15a strain or for the indicated comparisons as determined by a one-way ANOVA using Tukey’s correction for multiple comparisons (** $P < 0.01$, # $P < 0.0001$).
